# On the reliable inference of evolutionary histories without near reticulations

**DOI:** 10.64898/2026.12.03.771203

**Authors:** Niels Holtgrefe, Martin Frohn, Leo van Iersel, Steven Kelk

## Abstract

Phylogenetic networks are increasingly used to represent evolutionary histories featuring reticulation events: hybridization, introgression and other events where lineages merge. A prerequisite for reliable network inference is identifiability: different networks must give rise to different distributions of the data. Without identifiability, no method can be guaranteed to reconstruct the right network, even from perfect data. Here we show that, under several popular models, identifiability holds for a much larger class than previously known, which may contain arbitrarily many reticulations in complex arrangements. The main condition is that reticulation events are not too close: at least two lineages must branch off between any pair of nearby reticulation events. As we demonstrate, this alone is not enough: reticulation events must also be interpretable as merging coexisting populations. These local conditions suffice for identifiability, although, depending on the data and model, small cycles may have to be left unoriented. Specifically, we prove that binary, semi-directed networks satisfying these conditions are identifiable from quartet concordance factors of gene trees, both when gene trees are displayed by the network and when they arise under the network multispecies coalescent model, which also accounts for incomplete lineage sorting, as well as from site pattern frequencies under the Jukes-Cantor and Kimura two-parameter models. We show that most networks simulated with a birth-death-hybridization process fall inside the class when reticulation and extinction rates are low. Since our proofs rely on showing that networks in this class are determined by their displayed quartets, they provide a theoretical foundation for statistically consistent, quartet-based network inference without restrictions on the global shape of the network. We illustrate the applicability of our results by reanalyzing a data set for Puerto Rican *Anolis* lizards.

## 1 Introduction

Hybridization, introgression and other forms of gene flow between populations or species are now known to be widespread across the tree of life (Solís-Lemus 2026). Examples include the exchange of genetic material between bacterial lineages (Arnold et al. 2022) and between viral strains (Müller et al. 2022), the formation of new plant species through hybridization (Sanderson et al. 2023; Yardeni et al. 2026), and introgression between closely related reptiles (DeBaun et al. 2023; Pyron et al. 2025; Wogan et al. 2023), fish (Cui et al. 2013) and mammals (Lescroart et al. 2023). Such events leave conflicting signals in genomic data, and treating these signals as noise around a single tree can lead to incorrect inferences, even when large amounts of data are available (Dinh and Baños 2025). Phylogenetic networks extend phylogenetic trees to represent such reticulate evolutionary histories explicitly. In addition to speciation events, they contain *reticulations*: nodes with more than one parent lineage, each contributing a certain proportion of the genome (see Figure 1).

**Figure 1:**
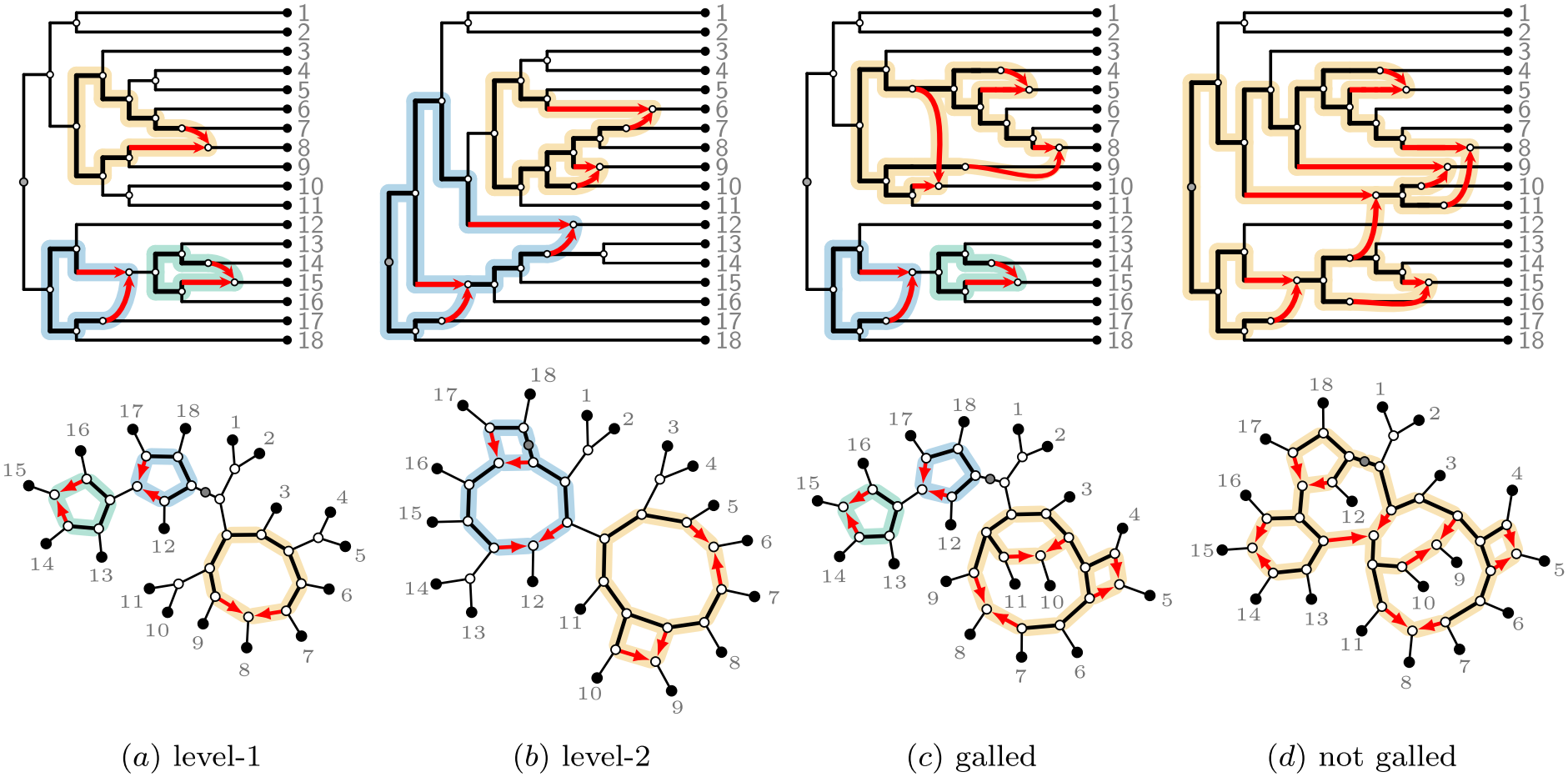
Phylogenetic networks with increasingly entangled reticulations on 18 taxa, shown as rooted networks (top row) and as the corresponding semi-directed networks (bottom row). Reticulation edges are drawn in red, blobs containing reticulations are highlighted by colored backgrounds, and the gray node in each semi-directed network marks the position of the root in the rooted network above it. In the rooted networks, directions are from left to right. (a) A level-1 network: each of its three blobs contains a single reticulation. (b) A level-2 network: each of its two blobs contains two reticulations. It is not galled, since in the blue blob, the parent lineages of one reticulation can only be traced back to a common ancestor through the other reticulation. (c) A galled level-3 network: the two parent lineages of each reticulation can be traced back to a common ancestor through speciation events only. It is of level-3; the yellow blob contains three reticulations. (d) A network that is not galled, since for two of its reticulations, the parent lineages can only be traced back to a common ancestor through another reticulation. It is of level 6, since its single blob contains six reticulations. All four networks lie in our class *H*: at least two lineages branch off between any two nearby reticulations and there are no proper shortcuts.

Many methods have been developed to infer phylogenetic networks from genomic data (see (Kong et al. 2025a; Solís-Lemus 2026) for recent overviews). Some operate directly on sequence data, while others first estimate gene trees from sequences. They typically assume a model of how the data arises along the network, and infer the network using, for instance, full likelihood (Yu et al. 2014) or Bayesian inference (Wen et al. 2016; Zhang et al. 2018b), composite likelihood (Kolbow et al. 2026b; Kong et al. 2025b; Solís-Lemus and Ané 2016), or quartet-based divide-and-conquer approaches (Allman et al. 2025b; Dai and Molloy 2026; Holtgrefe et al. 2025b; Willson and Warnow 2026). A guiding principle in the development of many of these methods is *identifiability* under the model: different networks must give rise to different (probability) distributions of the data. Otherwise, no method can distinguish them, however much data is available, so identifiability is a prerequisite for reliable, statistically consistent inference. The position of the root, for instance, can in general not be identified, and most recent methods therefore infer *semi-directed* (phylogenetic) networks, in which only the directions of reticulation edges are retained (Solís-Lemus and Ané 2016), and which can be rooted afterwards using an outgroup (Kinene et al. 2016). Moreover, most methods only consider classes of semi-directed networks for which identifiability is known.

The best-studied such class is that of *level-1* networks, in which reticulations are isolated from each other, in the sense that the corresponding cycles do not overlap (see Figure 1(a)). For these networks, strong identifiability results exist from sequences (Allman et al. 2022; Brits et al. 2026; Frohn et al. 2026; Gross and Long 2018; Gross et al. 2021; Hollering and Sullivant 2021), from gene trees (Allman et al. 2024; Baños 2019; Cummings et al. 2026; Solís-Lemus and Ané 2016; Tiley et al. 2025), and from average genetic distances (Xu and Ané 2022), under models with and without incomplete lineage sorting (ILS), which describes scenarios in which gene lineages fail to coalesce within a population (Maddison 1997). Real evolutionary histories, however, may contain regions where several reticulations are entangled. Such regions are called *blobs*, and a network is *level-k* if each blob contains at most *k* reticulations (see Figure 1 and see Section 2 for formal definitions). For networks of arbitrary level, research has focused on identifying broader features: the tree-like backbone, obtained by collapsing each blob (the *tree-of-blobs*) (Allman et al. 2023; Rhodes et al. 2026; Xu and Ané 2022), the order in which groups of taxa attach around certain blobs (Rhodes et al. 2025), and whether a network contains any reticulation at all (Brits et al. 2026). Identifiability of the full network beyond level-1 has been shown for certain level-2 networks (see Figure 1(b)) (Englander et al. 2025; Holtgrefe et al. 2025a), and, notably, for a subclass of *galled* networks (see Figure 1(c)), which can be of any level, but in which the two parent lineages of each reticulation can be traced back to a common ancestor through speciation events only (Allman et al. 2025a). All these classes restrict the global shape of the network, so that whether a reticulation is allowed can depend on other reticulations far away. A bound on the level limits the number of reticulations in a blob, however far apart they are, and in a galled network, an ancient hybridization at the base of a clade rules out later gene flow between that clade and outside lineages. Biologically, there is often no reason for such distant events to constrain each other, so real evolutionary histories may well lie outside all these classes, and thus outside the scope of existing identifiability results.

We show that a much larger class *ℋ* of networks is identifiable, including networks with arbitrarily many and arbitrarily entangled reticulations (see Figure 1(d)). This holds for gene trees, under models with and without ILS, and for sequences under the Jukes-Cantor (JC) (Jukes and Cantor 1969) and Kimura two-parameter (K2P) (Kimura 1980) models (see Table 1). The class is defined by conditions on pairs of nearby reticulations and on individual reticulations, and imposes no restriction on the overall shape of networks. Informally, a semi-directed network lies in H if it is binary and satisfies the following two conditions (see Section 2 for the formal definition).

**Table 1:** Overview of our identifiability results for networks in *ℋ* (Theorems 3.3 and 3.4). *Model*. Gene trees arise within the network under the displayed tree (DT) model, or the network multispecies coalescent model with either common (NMSC_com_) or independent (NMSC_ind_) inheritance; for the latter, we assume that no four-taxon subnetwork is anomalous (^*\**^). Sequences evolve along the gene trees under the JC or K2P substitution model. *Data*. Quartet concordance factors (qCFs) or site pattern frequencies, computed from one or two sampled individuals per taxon. *Identifiability*. In all cases, networks in *ℋ* are identifiable up to the position of the reticulation in 4-cycles (✓), as shown in the first column. The second column indicates whether the corresponding result also shows that these positions are identifiable (✓) or not (*×*).

| Model |  | Data |  | Identifiability |  |
| Gene trees | Substitution process | Summary | Samples | Up to 4-cycle orientation | Full network |
|---|---|---|---|---|---|
| DT | JC | site patterns | 1 | ✓ | ✓ |
|  | K2P | site patterns | 1 | ✓ | ✓ |
|  | – | qCFs | 1 | ✓ | × |
| NMSC<sub>com</sub> | – | qCFs | 1 | ✓ | × |
|  | – | qCFs | 2 | ✓ | ✓ |
| NMSC<sub>ind</sub><sup>*</sup> | – | qCFs | 1 | ✓ | × |
|  | – | qCFs | 2 | ✓ | ✓ |

i. *No near reticulations*: at least two lineages branch off between any two nearby reticulations. Nearby reticulations are hard to tell apart from the data, for example when a hybrid lineage hybridizes again before any lineage branches off. This condition ensures that each reticulation leaves its own trace in the sampled taxa. It strengthens the *tree-child* property (Cardona et al. 2009)—a biologically well-motivated and widely used assumption (Kong et al. 2022) that requires at least one such lineage—and follows the notion of near reticulations by Francis and Semple (2026).
ii. *No proper shortcuts*: the two parental populations of a reticulation event do not have an ancestor-descendant relationship. This is a reasonable assumption in cases where reticulations describe merging of populations that exist at the same time. *Normal* networks (Willson 2010)—which have been argued to be a natural class for representing evolutionary histories (Francis 2025)—exclude all such shortcuts. Since the root of a semi-directed network is unknown, we only disallow ‘proper’ shortcuts, which remain shortcuts however the network is rooted, the least restrictive version of this assumption.

Our identifiability results cover several models of how genomic data arise from a network, all based on many loci across the genome, each with its own gene tree. These gene trees may differ from the network (see Figure 6). We consider three different models for obtaining gene trees from a network. In the simplest case, each locus follows one of the two parent lineages at every reticulation, so that its gene tree is displayed by the network: the *displayed tree* (DT) model. Under the *network multispecies coalescent* model (Meng and Kubatko 2009; Yu et al. 2012), gene trees may moreover differ due to ILS, as lineages may fail to coalesce within a population. At a reticulation, lineages are then inherited either all from the same parent (NMSC_com_), as in the displayed tree model (Fogg et al. 2023), or independently (NMSC_ind_), for which we make a mild additional assumption, as in Ané et al. (2024).

We consider two types of data. The first are the gene trees, summarized by their *quartet concordance factors*: for every set of four taxa, the proportions of gene trees supporting each of the three possible four-taxon trees. This is how gene trees enter network inference methods such as SNaQ (Kolbow et al. 2026b; Solís-Lemus and Ané 2016) and `NANUQ`^+^ (Allman et al. 2025b). Under all three gene tree models, networks in *ℋ* are identifiable from quartet concordance factors up to the position of the reticulation in 4-cycles, i.e., up to reorienting such cycles. Under the network multispecies coalescent, sampling two individuals per taxon is sufficient to also identify such reticulations (Allman et al. 2025a). The second type of data are aligned sequences, summarized by their *site pattern frequencies*, that is, how often each combination of nucleotides occurs at the DNA sites. Site pattern frequencies are used by network inference methods such as `PhyNEST` (Kong et al. 2025b), and indirectly by Squirrel (Holtgrefe et al. 2025b), which combines four-taxon networks inferred from them (Barton et al. 2026; Martin et al. 2026). When sequences evolve along gene trees from the displayed tree model, networks in *ℋ* are identifiable from these under the JC and K2P models of nucleotide substitution. These results are summarized in Table 1.

To assess how often networks in *ℋ* arise, we simulate networks under a birth-death-hybridization process (Justison et al. 2023) using two types of reticulation: hybrid speciation and introgression. When the reticulation and extinction rates are low, almost all simulated networks fall in the class *ℋ*. With higher reticulation and/or extinction rate, the prevalence of *ℋ* goes down, but remains much larger than for level-1. We also illustrate that networks in *ℋ* can be inferred from real data, by reanalyzing data on Puerto Rican *Anolis* lizards (Wogan et al. 2023) with a recent extension of `SnaQ` that allows the search to be restricted to *ℋ* (Kolbow et al. 2026a). The inferred network lies outside all classes previously known to be identifiable, and fits the data better (in terms of composite likelihood score and bootstrap support) than the level-1 network inferred by Wogan et al. (2023).

The remainder of this paper is organized as follows. In Section 2, we introduce phylogenetic networks, and in particular our class *ℋ*, as well as the models of evolution that we consider and the setup of our simulations and empirical analysis. In Section 3, we first prove that networks in *ℋ* are determined, up to the position of reticulations in 4-cycles, by their *displayed quartets*: the four-taxon trees displayed by the network. This part of our argument is purely combinatorial and does not depend on any model of evolution. We then derive our identifiability results for specific models, relying on existing results for networks on four taxa (Allman et al. 2025a; Brits et al. 2026; Englander et al. 2025; Rhodes et al. 2025). The same approach can yield identifiability for future models or types of data, as soon as displayed quartets can be recovered from them on four taxa at a time. Next, we present the results of our simulations and of the empirical analysis. We conclude with a discussion in Section 4.

## 2 Materials and Methods

We first introduce phylogenetic networks and our class *ℋ*, and then the models of evolution, the data, and the notion of identifiability that we consider. Finally, we describe the setup of the simulation study and of the empirical analysis.

### 2.1 Phylogenetic networks and the class *ℋ*

We assume familiarity with basic terms such as parent, child and ancestor. Precise definitions of these terms, and of the additional notions used in our proofs, are given in Section A.

#### 2.1.1 Phylogenetic networks

Throughout, *X* denotes a set of at least two taxa. A *(binary) rooted (phylogenetic) network N* ^+^ on *X* is a directed acyclic multi-graph (i.e., all edges are directed, there are no directed cycles, and parallel edges are allowed) such that (i) there is a single *root*, with no parents and two children; (ii) the *leaves* have one parent and no children, and are bijectively labeled by the taxa in *X*; (iii) every other node is either a *tree node*, with one parent and two children, representing a speciation event, or a *reticulation (node)*, with two parents and one child, representing a reticulate event. The edges directed towards a reticulation are called *reticulation edges*. In this paper, we only consider *LSA networks*: no node other than the root lies on every directed path from the root to a leaf (that is, the root is the *least stable ancestor* of *X*). The part of a network above its least stable ancestor can in general not be recovered from data on the leaves. See Figure 2(a) for an example of a rooted network.

**Figure 2:**
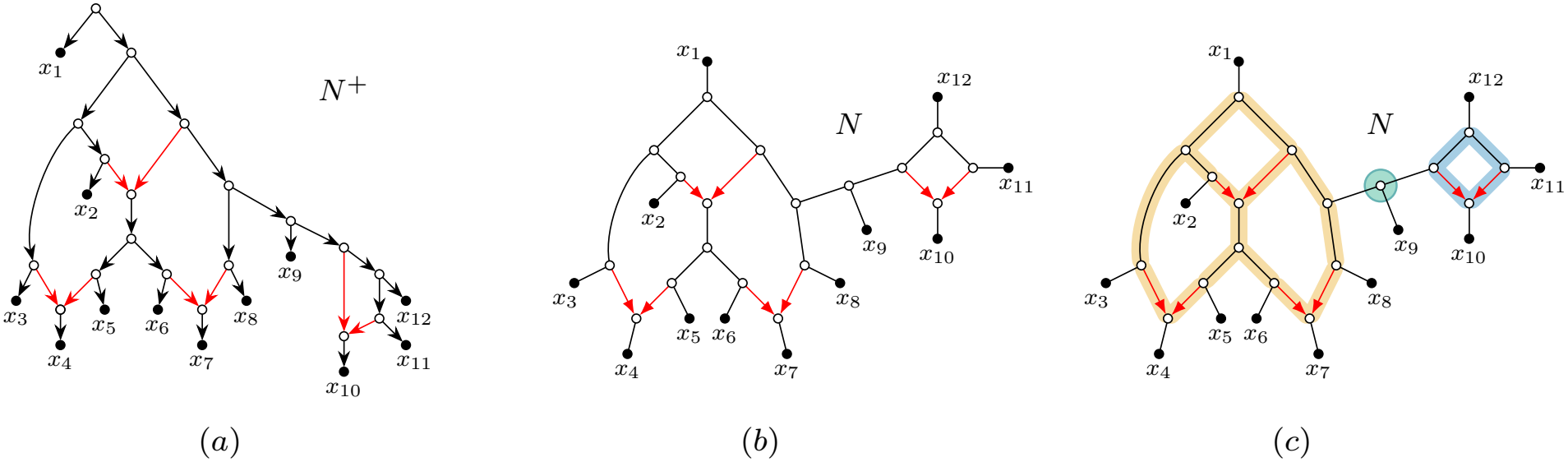
(a) A binary, rooted, phylogenetic, LSA network *N* ^+^ on *X* = {*x*_1_, …, *x*_12_*}*. Reticulation edges are shown in red. (b) The binary, semi-directed, phylogenetic network *N* on *X* obtained from *N* ^+^, so *N* ^+^ is a rooting of *N*, in which *x*_1_ can be viewed as an outgroup. The network *N* lies in *ℋ*. (c) The same semi-directed network *N*, with its three non-leaf blobs highlighted.

Even for LSA networks, the position of the root can in general not be recovered from the data we consider. We therefore mainly focus on the following networks, in which only some edges are directed and the others undirected, and parallel edges are still allowed (called a *mixed multi-graph*).

##### Definition 2.1.

A *(binary) semi-directed (phylogenetic) network N* on *X* is a mixed multi-graph that can be obtained from a binary, rooted, phylogenetic LSA network *N* ^+^ by removing the orientation of all edges except the reticulation edges, and suppressing the former root.

A rooted network *N* ^+^ giving rise to a semi-directed network *N* is called a *rooting* of *N*. Note that the root of *N* ^+^ subdivides an edge of *N*. In practice, a rooting is often chosen using an outgroup, as long as the root position this gives is compatible with the directions of the reticulation edges. See Figure 2(a) and (b) for an example, where *x*_1_ can be viewed as an outgroup. As for rooted networks, a node of *N* with two incoming directed edges is a *reticulation (node)*, these edges are its *reticulation edges*, and all other non-leaf nodes are *tree nodes*.

The *blobs* of a semi-directed network *N* are its maximal 2-edge-connected subgraphs, that is, its maximal subgraphs that cannot be disconnected by deleting a single edge. Every leaf is a blob, and we call all other blobs *non-leaf blobs* (see Figure 2(c)). A semi-directed network is *simple* if it has a single non-leaf blob, and *level-k* if each of its blobs contains at most *k* reticulations. A semi-directed network is *galled* if for every reticulation *r*, its two reticulation edges lie on a cycle containing no other reticulation edge. Informally, the two parent lineages of each reticulation can be traced back to a common ancestor through speciation events only (see Figure 1(c)). An *unrooted phylogenetic tree* is a semi-directed phylogenetic network without reticulations, so all its blobs are single nodes.

Two semi-directed networks *N*_1_ and *N*_2_ on X are *isomorphic*, written *N*_1_ ≅ *N*_2_, if there is a bijection between their nodes that preserves edges, edge directions and leaf labels. For *k* ≥ 2, a *k-cycle* is a cycle with exactly *k* nodes, ignoring edge directions. We write *N*_1_ ≅_4_ *N*_2_, and say that *N*_1_ and *N*_2_ are *isomorphic up to the orientation of 4-cycles*, if they are isomorphic, except possibly for the directions of edges in 4-cycles; that is, if there exists an isomorphism between their underlying undirected graphs that preserves leaf labels and the directions of all edges not contained in 4-cycles. We call the set of 4-cycles whose edge directions differ under this isomorphism *reoriented*.

#### 2.1.2 The class *ℋ*

The class *ℋ* is defined by three local conditions on the reticulations of a semi-directed network: no stacked and sibling reticulations, no near stacked and near sibling reticulations, and no proper shortcuts. We introduce these notions in turn.

Let *N* be a semi-directed network and let *r*_1_, *r*_2_ be reticulations of *N* in the same blob of *N*, not necessarily distinct. We call *r*_1_ and *r*_2_ *stacked* if one is a parent of the other (see Figure 3(a)) and *siblings* if they have a common parent *v*, with distinct reticulation edges from *v* to *r*_1_ and to *r*_2_ (see Figure 3(b)). Following Francis and Semple (2026), who introduced the following notions for rooted networks, we also consider pairs of reticulations that are one step further apart than stacked or sibling reticulations. If the child *v* of *r*_1_ (i.e., the unique node connected to *r*_1_ by an undirected edge) is a tree node and a parent of *r*_2_, then we call *r*_1_ and *r*_2_ *near stacked* (see Figure 3(c)). If a parent *v*_1_ of *r*_1_ and a parent *v*_2_≠ *v*_1_ of *r*_2_ are adjacent tree nodes, then we call *r*_1_ and *r*_2_ *near sibling* (see Figure 3(d)). We refer to stacked, near stacked, sibling and near sibling reticulations collectively as *near reticulations*.

**Figure 3:**
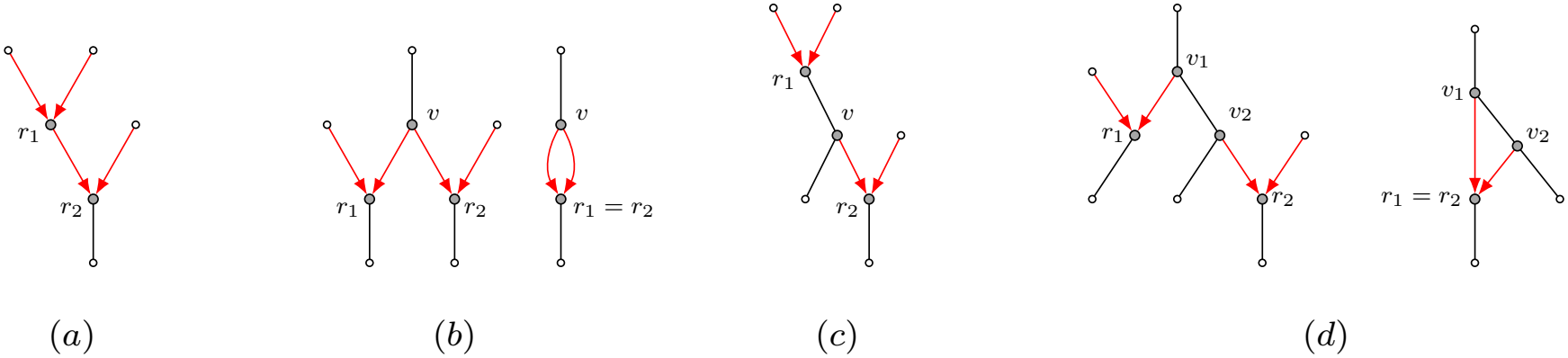
The four types of pairs of near reticulations *r*_1_ and *r*_2_ in a binary, semi-directed network. (a) Stacked reticulations: *r*_1_ is a parent of *r*_2_. (b) Sibling reticulations: *r*_1_ and *r*_2_ (with possibly *r*_1_ = *r*_2_) have a common parent *v*. (c) Near stacked reticulations: the child *v* of *r*_1_ is a tree node and a parent of *r*_2_. (d) Near sibling reticulations: *r*_1_ and *r*_2_ (with possibly *r*_1_ = *r*_2_) have adjacent tree nodes *v*_1_ and *v*_2_ as parents.

Note that a reticulation is never stacked or near stacked with itself. It is a sibling of itself precisely when its two reticulation edges have the same parent, that is, when they are parallel edges, and it is near sibling with itself precisely when its two parents are adjacent tree nodes, that is, when it lies in a 3-cycle. This gives the following observation.

**Observation 2.2**. *A semi-directed network without near reticulations has no parallel edges and no 3-cycles*.

Our final condition concerns shortcuts. In a rooted network *N* ^+^ on *X*, a *shortcut* is a reticulation edge from a node *u* to a reticulation *v* for which *u* is also an ancestor of the other parent of *r*; that is, the two parents of *r* have an ancestor–descendant relationship. In a semi-directed network, whether a reticulation edge is a shortcut depends on the rooting. We only forbid the strongest form of shortcuts: those that cannot be avoided by any rooting. Moreover, we only consider the blob containing the reticulation edge, so a rooting that prevents the edge from being a shortcut only needs to be compatible with this blob, not with the rest of the network. To make this precise, we associate a simple network with each blob. For a non-leaf blob *B* of a semi-directed network *N* on *X*, removing *B* from *N* partitions *X* into the leaf sets *X*_1_, …, *X*_*m*_ of the resulting components. The *network induced by B* is the simple network *N* (*B*) obtained from *N* by replacing, for each *i*, the component with leaf set *X*_*i*_ by a single leaf, labeled by the lexicographically smallest element of *X*_*i*_. A reticulation edge *e* in *B* is then a *proper shortcut* if, in every rooting of *N* (*B*), the edge *e*, or an edge obtained by subdividing *e* by the root, is a shortcut. Figure 4 illustrates this definition.

**Figure 4:**
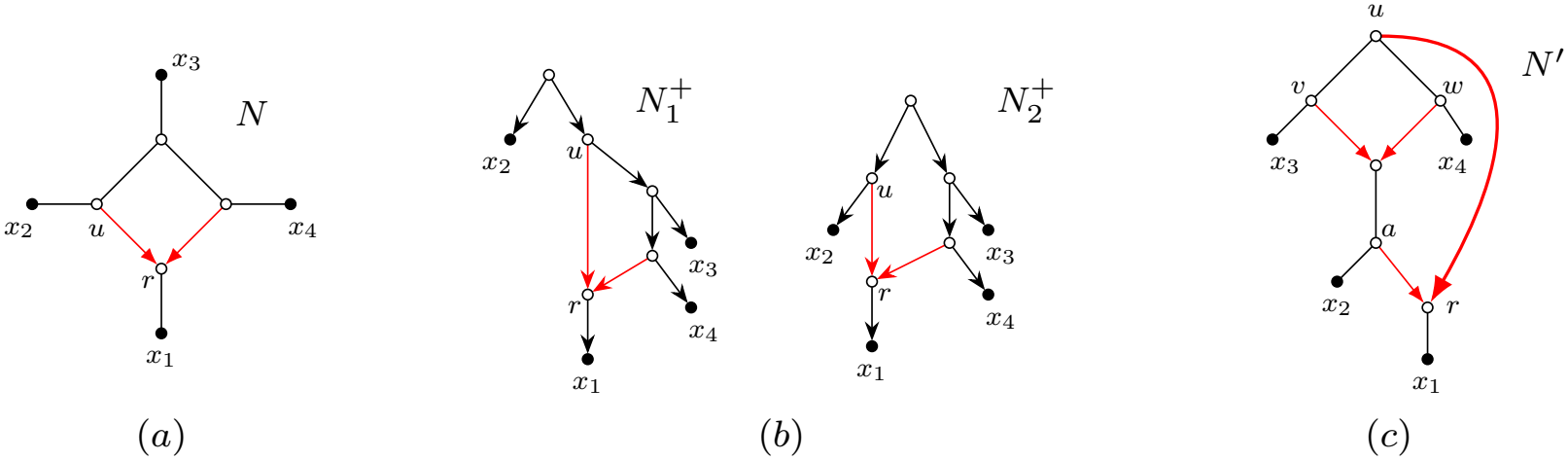
(a) A binary, semi-directed network *N* on *X* = *{x*_1_, *x*_2_, *x*_3_, *x*_4_*}*. It has a single non-leaf blob *B*, so *N* = *N* (*B*). (b) Two rootings 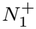 and 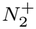 of *N*. The reticulation edge from *u* to *r* is a shortcut in 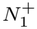, but not in 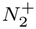, so it is not a proper shortcut of *N*. (c) A binary, semi-directed network *N*′ on *X* = *{x*_1_, *x*_2_, *x*_3_, *x*_4_*}*, again with a single non-leaf blob *B*′, so *N*′ = *N*′(*B*′). The reticulation edge from *u* to *r* (in bold) is a proper shortcut of *N*′, since it is a shortcut of all rootings *N*^′+^ of *N*′. In particular, every choice of root of *N*^′+^ subdivides an edge incident to *u, v*, or *w*, causing *u* to be an ancestor of *a* (the other parent of *r*) in *N*^′+^ and therefore the reticulation edge from *u* to *r* (or the reticulation edge obtained by subdividing it) to be a shortcut in *N*^′+^.

##### Definition 2.3.

A binary semi-directed network *N* on *X* lies in the class *ℋ* if

i. *N* has no stacked and no sibling reticulations;
ii. *N* has no near stacked and no near sibling reticulations;
iii. *N* has no proper shortcuts.

See Figure 1 and Figure 2(b) for examples of network in *ℋ*. Note that by Observation 2.2, networks in *ℋ* also have no parallel edges and no 3-cycles.

*Remark* 2.1. Readers familiar with phylogenetic networks may recognize some of the conditions in Definition 2.3 from the literature on rooted networks. Formal definitions of the following notions are given in Section S1 of the Supplementary Material. In rooted networks, the absence of stacked and sibling reticulations is exactly the classical ‘tree-child’ property, and a semi-directed network satisfies condition (i) precisely when all its rootings are tree-child, that is, when it is ‘strongly tree-child’ (Holtgrefe et al. 2026; Maxfield et al. 2025). Condition (iii) can be viewed as the most permissive semi-directed analogue of having no shortcuts: each reticulation edge only needs to be avoided as a shortcut by some rooting of its blob, which need not be a rooting of the entire network, and which may differ between reticulation edges. In particular, we show in the Supplementary Material that the ‘weakly normal’ networks, that is, those with a ‘normal’ rooting (tree-child and without shortcuts), without near stacked and near sibling reticulations form a proper subclass of *ℋ*. There, we also show that the networks shown to be identifiable from topological quartet information in Allman et al. (2025a), which are strongly tree-child, galled networks with certain additional cycle restrictions, form a proper subclass of *ℋ*.

### 2.1.3 Displayed quartets

Our main result concerns the quartets that a network displays, which the data under our models contain information about. An unrooted phylogenetic tree *T* on *X* is *displayed* by a semi-directed network *N* on *X* if it can be obtained from *N* by deleting, for each reticulation, one of its reticulation edges, and then recursively deleting leaves not in *X* and exhaustively suppressing nodes with two neighbours. A *displayed quartet (tree)* of *N* is a tree obtained from a displayed tree of *N* by restricting it to four leaves, that is, by deleting all other leaves and suppressing nodes with two neighbours (see Figure 5). For four leaves *a, b, c, d* ∈ *X* we write *ab*|*cd* for the quartet tree in which *a* and *b* are separated from *c* and *d* by an internal edge; the other two possible quartet trees on these leaves are *ac*|*bd* and *ad*|*bc*. A displayed quartet thus describes which pairs of the four taxa are most closely related along one of the branching histories of the network. The set *Q*(*N*) of displayed quartets of *N* records, for each four-element subset of *X*, which of the three quartet trees on it are displayed.

**Figure 5:**
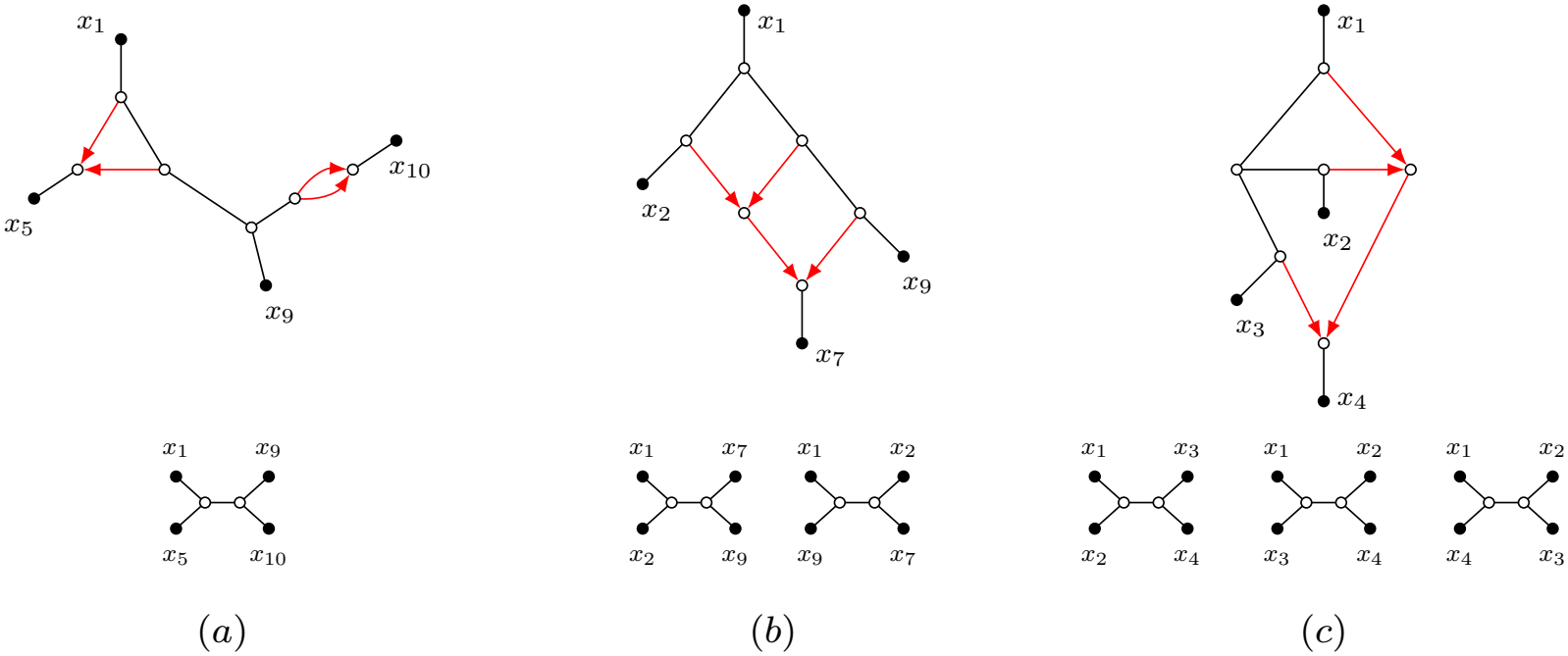
*Top*: Three subnetworks of the semi-directed network *N* from Figure 2 induced by *Y*_1_ = *{x*_1_, *x*_5_, *x*_9_, *x*_10_*}* (a), *Y*_2_ = *{x*_1_, *x*_2_, *x*_7_, *x*_9_*}* (b), and *Y*_3_ = *{x*_1_, *x*_2_, *x*_3_, *x*_4_*}* (c). *Bottom*: The displayed quartets of the three subnetworks. The sets of quartets on *Y*_1_, *Y*_2_, and *Y*_3_ are resolved (a), circular (b), and full (c), respectively.

Let *N* be a semi-directed network on *X*. We call a four-element set *Y* ⊆ *X resolved, circular* or *full* in *N* if *N* displays one, two or three quartets on *Y*, respectively. We call two semi-directed networks *N*_1_ and *N*_2_ on *X quartet-consistent* if *Q*(*N*_1_) = *Q*(*N*_2_), that is, if they display exactly the same quartets. We call *N*_1_ and *N*_2_ *weakly quartet-consistent* if they display the same quartets on every four-element set *Y* ⊆ *X* that is resolved in *N*_1_ or *N*_2_, or circular in both. Thus, weakly quartet-consistent networks need not display the same quartets on all sets of four taxa, but they do on these sets. As we will see, these are the sets on which the data under our models determine the displayed quartets. Clearly, quartet-consistent networks are also weakly quartet-consistent.

Finally, for a semi-directed network *N* on *X* and *Y* ⊆ *X*, the *subnetwork induced by Y* is the semi-directed network *N* |_*Y*_ on *Y* that consists of the parts of *N* connecting the taxa in *Y*; a formal definition is given in Section A (see Figure 5). A semi-directed network on four taxa is a *4-sunlet* if it is simple and has a single reticulation; its non-leaf blob is then a 4-cycle (see, for example, Figure 4(a)).

### 2.2 Models of evolution and identifiability

We consider two types of data: gene trees, summarized by quartet concordance factors, and aligned sequences, summarized by site pattern frequencies. We first describe the parameters of the network, then the models generating each type of data, and finally what it means for networks to be identifiable from these data.

#### 2.2.1 Metric networks

In the models we consider, a rooted network *N* ^+^ represents a species network, whose edges represent populations, and whose reticulations represent hybridization, introgression or other events where lineages merge. The network *N* ^+^ is *metric* if every edge *e* is assigned a length *ℓ*(*e*) *>* 0 and every reticulation edge is assigned an *inheritance probability γ*(*e*) ∈ (0, 1), and the inheritance probabilities of the reticulation edges of a reticulation sum to one (see Figure 6(a)). Here, *γ*(*e*) is the proportion of the genome inherited along *e*. Depending on the model, the edges may carry further numerical parameters, such as population sizes and substitution rates. We write *θ* for the vector of all numerical parameters of *N*^+^, and Θ_*N*+_ for the set of their possible values.

**Figure 6:**
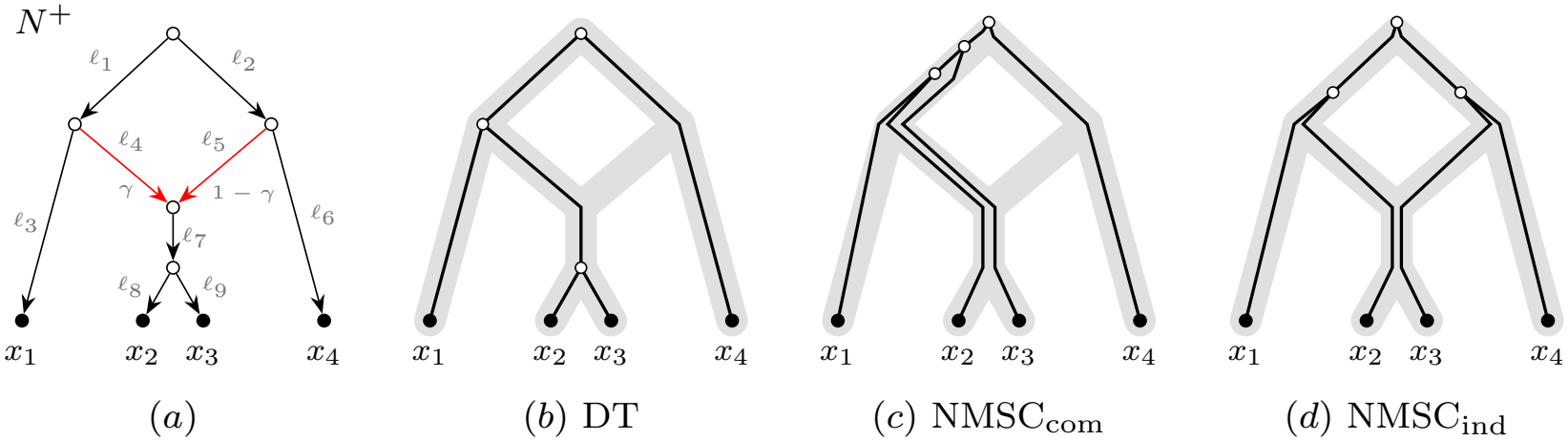
(a) A binary, metric, rooted network *N* ^+^ on *{x*_1_, *x*_2_, *x*_3_, *x*_4_*}* with edge lengths *ℓ*_1_, …, *ℓ*_9_, whose two reticulation edges have inheritance probabilities *γ* and 1 *− γ*. (b)–(d) A gene tree (black) forming within the populations of *N* ^+^ (grey) under the three models; coalescences are marked by white nodes. (b) Under DT, the gene tree is a displayed tree: the lineages of the locus follow one reticulation edge, and coalesce exactly at the speciation nodes. (c) Under NMSC_com_, all lineages of the locus follow the same reticulation edge, but lineages may fail to coalesce within a population (incomplete lineage sorting). Here, the lineages of *x*_2_ and *x*_3_ do not coalesce below the reticulation, and the lineage of *x*_1_ coalesces with that of *x*_2_ first. The resulting gene tree is not displayed by *N* ^+^. (d) Under NMSC_ind_, each lineage independently follows one of the two reticulation edges: here, the lineages of *x*_2_ and *x*_3_ are inherited from different parent populations. The resulting gene tree is again not displayed by *N* ^+^.

#### 2.2.2 Models of gene tree formation

We consider three models of gene tree formation on a metric rooted network *N* ^+^, following Allman et al. (2025a). Here, edge lengths are measured in coalescent units, that is, in generations divided by the effective population size. The parameters *θ* thus consist of the edge lengths and the inheritance probabilities of the network. Each locus has a gene tree on the sampled individuals, and different loci are independent. See Figure 6 for illustrations of the three models.

Under the *displayed tree* (DT) model, the gene tree of a locus is a tree displayed by *N* ^+^. It is obtained by independently choosing, at each reticulation, one of its reticulation edges *e* with probability *γ*(*e*), and deleting the other. Under the *network multispecies coalescent* (NMSC) model, lineages are traced backward in time from the sampled individuals (Meng and Kubatko 2009; Yu et al. 2012). Two lineages *coalesce* when they find their most recent common ancestor, at which point they merge into a single lineage, and the order in which lineages coalesce determines the gene tree. Since lineages need not coalesce within the population in which they meet, the gene tree may differ from all displayed trees, a phenomenon known as *incomplete lineage sorting*. At a reticulation, every lineage passes into one of the reticulation edges. Under *common inheritance* (NMSC_com_), all lineages of a locus that reach the reticulation choose the same edge *e*, with probability *γ*(*e*) (Fogg et al. 2023). So the locus follows a displayed tree chosen as under DT, and its gene tree forms within that tree under the multispecies coalescent. Under *independent inheritance* (NMSC_ind_), each lineage chooses an edge independently, again with probability *γ*(*e*) for edge *e* (Ané et al. 2024).

Under each of the three models, a metric rooted network *N* ^+^ generates random rooted gene trees on *X*. As a summary of these gene trees, we use the *quartet concordance factors* (qCFs). For four distinct taxa *a, b, c, d* ∈ *X*, the qCF of the quartet tree *ab*|*cd* is the probability that *ab*|*cd* is displayed by the gene tree, after unrooting it as in Definition 2.1. The qCFs of {*a, b, c, d*} are the qCFs of the three quartet trees *ab*|*cd, ac*|*bd* and *ad*|*bc*. In practice, qCFs are estimated as the proportions of loci whose gene trees display each quartet tree. Under all three models, the qCFs depend only on the semi-directed network *N* and not on *N* ^+^ (Solís-Lemus and Ané 2016).

The above corresponds to sampling a single individual from every taxon, which we call *one sample per taxon*. With *two samples per taxon*, two individuals are sampled from every taxon, both starting as lineages at the corresponding leaf. The gene trees are then trees on the sampled individuals, and the qCFs are defined in the same way for all sets of four individuals. These include the qCFs with one sample per taxon.

A metric rooted network on four taxa is *anomalous* if it displays a quartet tree *q* but not a quartet tree *q*′, while the qCF of *q* is smaller than that of *q*′ (Ané et al. 2024). In other words, a quartet tree that the network does not display is more frequent among the gene trees than one that it does. Under DT and NMSC_com_, no metric network on four taxa is anomalous (Rhodes et al. 2025, Section 6.2). Under NMSC_ind_, anomalies can occur (Ané et al. 2024). For this model, some of our results therefore assume that (*N* ^+^, *θ*) has *no anomalies*, that is, that its restrictions to four taxa are not anomalous (Rhodes et al. 2025, Assumption 3).

#### 2.2.3 Models of sequence evolution

We also let sequences evolve along the gene trees, under DT. So the gene tree of a locus is a rooted tree displayed by *N* ^+^, chosen as above, and all sites of the locus evolve along it. In this model, edge lengths are measured in expected substitutions per site. Along each edge *e* of the gene tree, substitutions follow a continuous-time Jukes-Cantor (JC) (Jukes and Cantor 1969) or Kimura two-parameter (K2P) (Kimura 1980) process for time *ℓ*(*e*), with uniform root distribution. The parameters *θ* thus consist of the edge lengths, the inheritance probabilities and the substitution rates.

As a summary of the sequences, we use the *site pattern frequencies*: for every assignment of nucleotides to the taxa, the probability that a site shows this pattern at the leaves, with one sample per taxon. In practice, site pattern frequencies are estimated as the proportions of sites in the alignment that show each pattern. These frequencies do not depend on how the sites are grouped into loci, and they depend only on the semi-directed network *N* and not on its rooting (Gross and Long 2018; Gross et al. 2021).

#### 2.2.4 Generic and full identifiability

A model assigns to every metric rooted network (*N* ^+^, *θ*) a probability distribution of the data, such as the gene trees of a large number of loci, or the aligned sequences of the taxa. As described above, rather than this full distribution, we use a *summary (statistic)* of it: a vector computed from the distribution, namely the qCFs or the site pattern frequencies. For a semi-directed network *N*, we let *ℳ*_*N*_ be the set of all values of the summary for (*N* ^+^, *θ*), where *N* ^+^ ranges over all rootings of *N*, and *θ* over all parameters in Θ_*N*+_. That is, *ℳ*_*N*_ contains all values of the summary that *N* can produce.

Let *C* be a class of semi-directed networks on *X*. Networks in *C* are *fully identifiable* from a summary if 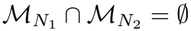 for all *N*_1_, *N*_2_ ∈ C with *N*_1_ ≇*N*_2_. They are *generically identifiable* if this holds after removing a set of measure zero from each parameter set Θ_*N*+_. In words, full identifiability means that two distinct networks in *C* never give the same summary, and generic identifiability means that this holds except possibly for a negligible set of parameter values. If we say that networks in *C* are (fully or generically) identifiable *up to* ≅_4_, we mean the same with “*N*_1_ ≇*N*_2_” replaced by “*N*_1_ ≇_4_ *N*_2_”.

### 2.3 Simulation study

To assess how often networks in *ℋ* arise under a model of reticulate evolution, we simulated networks and recorded for each whether it lies in *ℋ* and, if not, which conditions it fails.

Following Justison and Heath (2024), we simulated rooted networks using `SiPhyNetwork` (Justison et al. 2023), which implements a birth-death-hybridization process. We used the general sampling approach (Hartmann et al. 2010) to obtain networks with exactly *n* extant taxa; extinct lineages were removed from the resulting networks. In this process, each lineage speciates at rate *λ*, goes extinct at rate *µ*, and forms a reticulation with any other given lineage at rate *ν*. Since we are only concerned with the topology of the networks, and not their branch lengths or inheritance probabilities, only rates relative to the speciation rate are relevant. We therefore set *λ* = 1 and describe extinction and reticulation by the *relative extinction rate* (or *turnover*) *ε* = *µ/λ* and the *per-lineage reticulation rate ϕ* = *νn/λ*, which is roughly the rate at which a lineage takes part in a reticulation, relative to speciation, once the clade has *n* lineages. We considered two types of reticulation. Under *hybrid speciation*, a new lineage arises while both parental lineages persist, as in allopolyploid or homoploid hybrid speciation. Under *introgression*, the hybrid lineage replaces one of its parents, so that one lineage receives genetic material from another and continues. Note that all networks simulated under this model are binary, as every event involves no more than two lineages.

We used *n* ∈ {25, 50, 100, 200}, a range from the size of current network analyses to that of larger phylogenomic datasets. Extinction rates cannot be reliably estimated from phylogenies of extant taxa (Louca and Pennell 2020), so we considered a low and high extinction scenario, *ε* ∈ {0.1, 0.9}, as in (Ané et al. 2024). Similarly, since direct estimates of reticulation rates are scarce, we used a broad range of per-lineage reticulation rates, *ϕ* ∈ {0.01, 0.025, 0.05, 0.075, 0.1, 0.25, 0.5, 0.75, 1}, covering scenarios with few to abundant reticulation.

We simulated 1,000 rooted networks for each of the 144 combinations of the type of reticulation, *n, ε* and *ϕ*, giving 144,000 networks in total. From each network, we first removed everything above the least stable ancestor of its taxa, giving a rooted LSA network, which we then turned into a semi-directed network. The conditions of *ℋ* imply that its networks contain no small reticulated substructures: parallel edges and 3-cycles (see Observation 2.2), and small blobs that contain a reticulation but are joined to the rest of the network by only two or three edges. These cannot be identified from displayed quartets, but suppressing them does not affect the identifiability of the rest of the network. We therefore classified the networks obtained by suppressing these substructures. See Section S2 of the Supplementary Material for formal definitions and details.

For each of the resulting networks, we then used `PhyloZoo` (Holtgrefe 2026) to check whether it lies in *ℋ*, and whether it would if conditions of *ℋ* were relaxed: first allowing near-stacked and near-sibling reticulations, then also stacked and sibling reticulations, and finally also proper shortcuts. We also recorded whether the network was a tree or level-1 network.

### 2.4 Empirical analysis of Puerto Rican *Anolis* lizards

We reanalyzed the data of Wogan et al. (2023) on Puerto Rican *Anolis* lizards, a classic example of adaptive radiation (Losos et al. 1998), in which hybridization may have generated new diversity. The 10 species on Puerto Rico belong to three lineages that colonized the island independently: *A. cuvieri, A. occultus* and the cristatellus series, whose eight species diversified on the island into a range of habitats and body forms. Using whole genomes of all 10 species, Wogan et al. (2023) found evidence of introgression at several stages of this diversification, including an ancient reticulate origin of a clade of five species.

To infer a network, Wogan et al. (2023) used `SNaQ` v1.0 (Solís-Lemus and Ané 2016), which searches the space of semi-directed level-1 networks. `SNaQ` scores a network by a composite likelihood of the qCFs, using the expected qCFs under NMSC. It finds a network with at most a pre-specified number of *h* reticulations by a heuristic search: starting from a given network, it repeatedly proposes local changes, such as moving a reticulation edge, and accepts those that improve the score. A single run stops after *N*_fail_ consecutive proposals have failed to improve the score, and the best network over several independent runs is reported. Since the score generally improves as *h* increases, *h* is usually chosen with a slope heuristic (Solís-Lemus and Ané 2016): the number of reticulations after which the score stops improving substantially. In this way, Wogan et al. (2023) inferred a network with three reticulations, but noted that all their candidate networks fitted the data poorly to some extent, and that the history of the group may involve more reticulation.

We used `SNaQ` v2.0 (Kolbow et al. 2026a), which allows users to restrict the search to their own class of networks^1^. As input, we used the qCFs computed by Wogan et al. (2023) from RAxML (Stamatakis 2014) gene trees of between 1,520 and 1,776 loci per quartet, for the 10 species and the mainland outgroup *A. frenatus*. We then inferred networks restricted to *ℋ* with at most *h* reticulations, for *h* ∈ {0, …, 9}. Each search for *h* ≥ 1 started from the best network for *h* − 1, and the search for *h* = 0 started from the `ASTRAL-III` (Zhang et al. 2018a) tree of Wogan et al. (2023). We used 500 independent runs per search and *N*_fail_ = 200, instead of the default of 50, to explore the search space more thoroughly; all other settings were the defaults. As Wogan et al. (2023), we selected the number of reticulations with the slope heuristic.

To assess support of the features of the network, we ran 100 bootstrap replicates with the `bootsnaq` function, as in Wogan et al. (2023). For each replicate, one of the 100 `RAxML` bootstrap gene trees of each locus is drawn at random, qCFs are computed from these trees, and 10 searches are run with the selected number of reticulations, restricted to *ℋ* and starting from our selected network. Support values are computed on the networks rooted at the outgroup *A. frenatus*. For a tree edge, support is the percentage of bootstrap networks whose *major tree* (obtained by keeping at each reticulation only the reticulation edge with the larger inheritance probability) has an edge separating the same taxa (that is, the same clade below the edge). A reticulation is described by its *hybrid clade*, the taxa below it, and by the two *sister clades* at which its parents attach. For a reticulation edge, support is the percentage of bootstrap networks with a reticulation with the same hybrid clade and with a parent at the same sister clade as this edge.

## 3 Results

We first show that networks in *ℋ* are determined by their displayed quartets, and use this to obtain identifiability under the models of evolution described above. We then present the results of the simulation study and of the empirical analysis.

### 3.1 Networks in *ℋ* are determined by their quartets

Our main combinatorial result shows that networks in *ℋ* are determined by their displayed quartets, up to the orientation of their 4-cycles. We in fact prove a stronger statement: it suffices that two networks are weakly quartet-consistent. Recall that this means that they display the same quartets on every set of four taxa that is resolved in one of the networks or circular in both. We need this stronger version for our identifiability results below, since these are the displayed quartets that we can recover from the data. Below the theorem, we give a sketch of its proof; the full proof, including all supporting lemmas, is given in Section B.

#### Theorem 3.1.

*Let N*_1_ *and N*_2_ *be networks in ℋ on X*. *Then N*_1_ ≅_4_ *N*_2_ *if and only if N*_1_ *and N*_2_ *are weakly quartet-consistent*.

*Proof sketch*. The forward implication holds since reorienting a 4-cycle does not change the displayed quartets (Lemma B.14). For the backward implication, suppose that *N*_1_ and *N*_2_ are weakly quartet-consistent. Weakly quartet-consistent networks have the same *tree-of-blobs*: the tree obtained by contracting each blob to a single node (Proposition B.6). It therefore suffices to consider simple networks. We proceed by induction on the number of leaves *n* = |*X* |. For *n* ≤ 4, both networks are trees or 4-sunlets, and the claim follows directly. For *n* ≥ 5, we first show that *N*_1_ and *N*_2_ have a common *reticulation leaf x*, whose parent is a reticulation in both networks (Lemma B.10). For this, we take a minimal set of leaves whose deletion makes the networks no longer simple. Using the absence of near reticulations, we show that such a set exists and that any leaf in it is such a common reticulation leaf. Deleting *x* then gives weakly quartet-consistent networks *N*_1_ − *x* and *N*_2_ − *x* in *ℋ*, so *N*_1_ − *x* ≅_4_ *N*_2_ − *x* by induction. Finally, *N*_*i*_ is obtained from *N*_*i*_ − *x* by attaching *x* as a reticulation leaf at a pair of edges, its *attachment pair*. Using that there are no proper shortcuts, we show that the displayed quartets containing *x* determine this pair (Lemma B.13), so that *N*_1_ ≅_4_ *N*_2_. △

In particular, if *N*_1_ and *N*_2_ contain no 4-cycles, then *N*_1_ and *N*_2_ are weakly quartet-consistent if and only if *N*_1_ ≅ *N*_2_. In general, the only remaining ambiguity, the orientation of 4-cycles, disappears when the four-taxon subnetworks that are 4-sunlets can be told apart. We state this formally in Corollary 3.2; its proof is analogous to that of Theorem 3.1, and is also given in Section B.

#### Corollary 3.2.

*Let N*_1_ *and N*_2_ *be networks in ℋ on X*. *Then N*_1_ ≅ *N*_2_ *if and only if N*_1_, *N*_2_ *are weakly quartet-consistent and N*_1_|_*Y*_ ≅ *N*_2_|_*Y*_ *for every four-element Y* ⊆ *X for which N*_1_|_*Y*_ *and N*_2_|_*Y*_ *are* 4*-sunlets*.

Theorem 3.1 no longer holds if the condition that networks have no proper shortcuts is dropped from the definition of *ℋ*. Figure 7 shows two networks that satisfy all other conditions of *ℋ* and that are quartet-consistent, but that are not isomorphic, even up to reorienting 4-cycles. In contrast, small cycles and blobs, which the conditions of *ℋ* exclude, are not themselves determined by the displayed quartets, but they do not prevent the rest of the network from being determined by them. In Section S2 of the Supplementary Material, we make this precise for a larger class *ℋ*^*\**^, which only requires that a network belongs to *ℋ* after suppressing its parallel edges, 3-cycles, and its blobs that are joined to the rest of the network by only two or three edges. We show that two networks in *ℋ*^*\**^ have the same quartets if and only if they are isomorphic up to reorienting 4-cycles and suppressing these small cycles and blobs.

**Figure 7:**
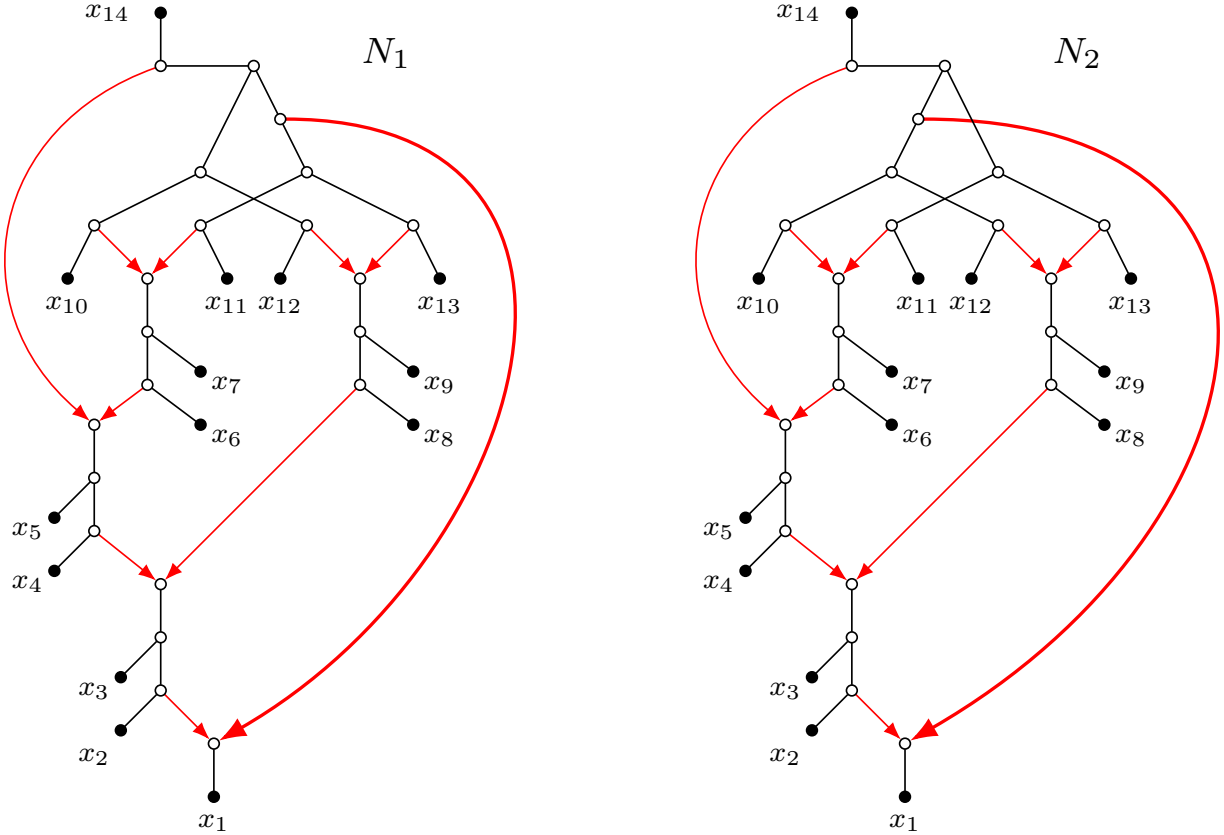
Two binary, semi-directed networks *N*_1_ and *N*_2_ on *X* = *{x*_1_, …, *x*_14_*}*. The two networks are not isomorphic, but they are quartet-consistent (i.e., they share the exact same displayed quartets), as verified with `PhyloZoo` (Holtgrefe 2026). Even up to reorienting 4-cycles, the networks are not isomorphic, since neither of them contains a 4-cycle. Both networks satisfy all conditions of the class *ℋ* (Definition 2.3), except for condition (iii): they both have a proper shortcut (highlighted in bold).

### 3.2 Identifiability of networks in *ℋ*

Using our combinatorial results from the previous subsection, we now obtain identifiability results under the studied models: Theorem 3.3 for qCFs under models of gene tree formation, and Theorem 3.4 for site pattern frequencies under models of sequence evolution. Table 1 summarizes both results. Their proofs follow the same approach. We first show, by collecting existing results on networks on four taxa, that the data determine the displayed quartets on every set of four taxa that is resolved in one of the networks or circular in both, so that two networks giving the same data are weakly quartet-consistent. Identifiability up to the orientation of 4-cycles then follows from Theorem 3.1. Where the data also distinguish the 4-sunlets on four taxa, identifiability of the full network follows from Corollary 3.2. Below, we briefly outline the existing results we rely on; full proofs of the two theorems are given in Section C.

We first consider the three models of gene tree formation, with qCFs as data. Under DT, a quartet tree has a positive qCF precisely when it is displayed, so the qCFs determine all displayed quartets. Under NMSC_com_ and NMSC_ind_, the qCFs of a set of four taxa generically determine whether it is resolved, and if so by which quartet tree (Allman et al. 2023; 2025a; Rhodes et al. 2025). If the set is circular, the two displayed quartet trees have the two largest qCFs, provided that there are no anomalies (Rhodes et al. 2025). With two samples per taxon, the qCFs also generically determine whether a network on three taxa has a 3-cycle (Allman et al. 2025a), and hence the topology of the four-taxon subnetworks that are 4-sunlets is determined.

#### Theorem 3.3.

a. *Under* DT, *semi-directed networks in* ℋ *are fully identifiable up to* ≅_4_ *from qCFs with one sample per taxon*.
b. *Under* NMSC_*com*_, *and under* NMSC_*ind*_ *with no anomalies, semi-directed networks in ℋ are generically identifiable up to* ≅_4_ *from qCFs with one sample per taxon*.
c. *Under* NMSC_*com*_, *and under* NMSC_*ind*_ *with no anomalies, semi-directed networks in ℋ are generically identifiable from qCFs with two samples per taxon*.

Next, we consider sequences evolving along the gene trees under the JC or K2P model, with site pattern frequencies as data. Two networks have different site pattern frequencies whenever their displayed quartets on some set of four taxa differ (Englander et al. 2025), so networks with the same site pattern frequencies are quartet-consistent. Moreover, distinct 4-sunlets have different site pattern frequencies (Brits et al. 2026). Both results hold for all parameter values, which gives full identifiability.

#### Theorem 3.4.

*Under* DT *with JC or K2P, semi-directed networks in ℋ are fully identifiable from site pattern frequencies with one sample per taxon*.

### 3.3 Prevalence of networks in H in simulations

Figures 8 and 9 show the percentage of simulated networks that lie in *ℋ*, for hybrid speciation and introgression, respectively, and for each number of taxa *n*, relative extinction rate *ε* and per-lineage reticulation rate *ϕ*. They also show the percentage that would lie in *ℋ* if some of its conditions were relaxed, and the percentage of trees and level-1 networks. Each percentage is based on 1,000 networks, and its 95% confidence interval is at most ±3.1 percentage points.

**Figure 8:**
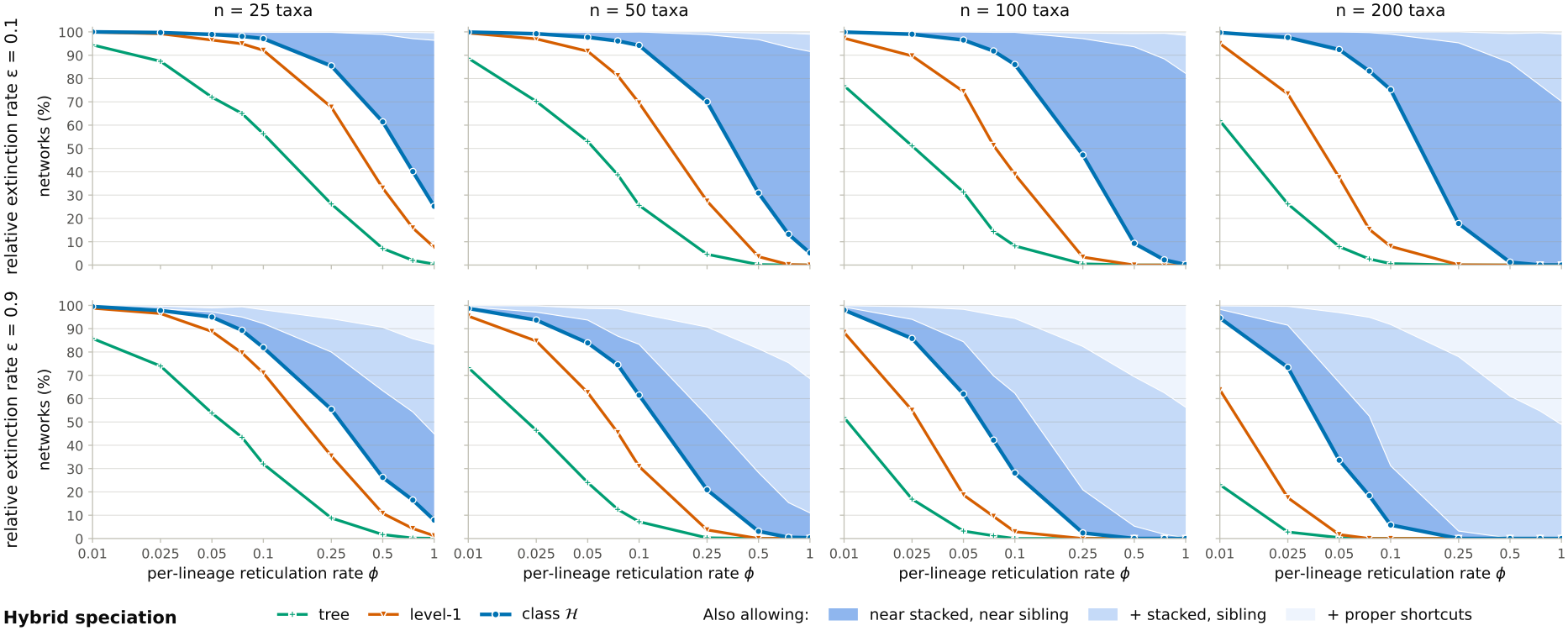
Percentage of simulated networks that are trees, level-1 networks or in *ℋ*, for reticulation by hybrid speciation. Columns show the number of taxa *n*, rows the relative extinction rate *ε*, and the horizontal axis the per-lineage reticulation rate *ϕ* (log scale). Each point is based on 1,000 networks. Reading upwards from the line for *ℋ*, the darkest band adds the networks that would lie in *ℋ* if near-stacked and near-sibling reticulations were allowed. The middle band adds those that would lie in it if, in addition, stacked and sibling reticulations were allowed. The lightest band contains the remaining networks, which are thus all networks that have a proper shortcut.

**Figure 9:**
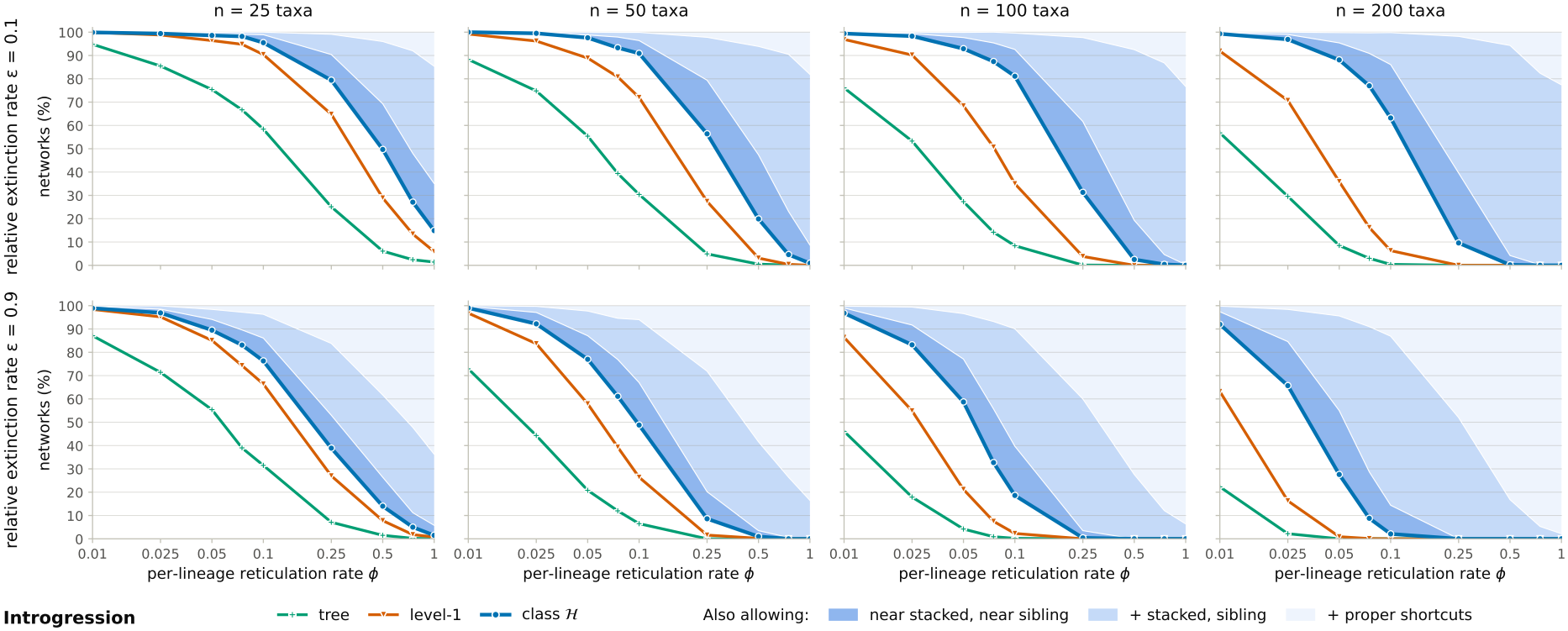
Percentage of simulated networks that are trees, level-1 networks or in *ℋ*, for reticulation by introgression. Columns show the number of taxa *n*, rows the relative extinction rate *ε*, and the horizontal axis the per-lineage reticulation rate *ϕ* (log scale). Each point is based on 1,000 networks. Reading upwards from the line for *ℋ*, the darkest band adds the networks that would lie in *ℋ* if near-stacked and near-sibling reticulations were allowed. The middle band adds those that would lie in it if, in addition, stacked and sibling reticulations were allowed. The lightest band contains the remaining networks, which are thus all networks that have a proper shortcut.

The two types of reticulation give a similar overall pattern. Our range of reticulation rates spans networks with few to many reticulations. For example, for low extinction rate (*ε* = 0.1), the average number of reticulations per 100 taxa varied from 0.2 (at *ϕ* = 0.01) to 19 (under hybrid speciation with *ϕ* = 1) or 25 (under introgression with *ϕ* = 1). At low rates, almost all networks lie in *ℋ*, and this share declines as reticulations become more frequent. It also declines with the number of taxa, as larger networks contain more reticulations that can end up close to each other, and with extinction, since a clade with more extinction takes longer to reach *n* taxa, so that more reticulations occur. Nevertheless, networks in *ℋ* remain far more common than level-1 networks or trees: at *n* = 200, *ε* = 0.1 and *ϕ* = 0.1, 75% of the networks lie in *ℋ*, against 8% level-1 networks and fewer than 1% trees under hybrid speciation, and 63%, 6% and fewer than 1% under introgression. Networks in *ℋ* are thus most common under hybrid speciation, with low extinction, and at low to moderate reticulation rates.

The blue bands show why networks may not be in *ℋ*. With low extinction under hybrid speciation, almost all networks outside *ℋ* fall in the darkest band, so they would lie in *ℋ* if near stacked and near sibling reticulations were allowed: at *n* = 200, *ε* = 0.1 and *ϕ* = 0.25, only 18% of the networks lie in *ℋ*, but 95% would if these were allowed. The middle band is hardly visible here at low to moderate rates. This follows from the model: under hybrid speciation, a reticulation creates a new lineage, and every later event on it first produces a speciation, so stacked and sibling reticulations can only arise when intermediate lineages go extinct. Under introgression, by contrast, the receiving lineage continues directly below the reticulation, so a lineage that takes part in two reticulations before speciating gives stacked or sibling reticulations even without extinction. Accordingly, under introgression the middle band grows for *ϕ >* 0.1, and above this rate it contains a large part of the networks outside *ℋ*. Proper shortcuts, finally, are rare under both types with low extinction, so the lightest band is hardly visible: every reticulation joins two lineages that exist at the same time, so shortcuts (and hence, proper shortcuts) can only arise through extinction.

With high extinction, the middle and lightest bands become much larger. The middle band is large under both types, and at higher rates proper shortcuts become common as well, so the lightest band also becomes wide: at *n* = 200, about half of the networks have a proper shortcut under introgression at *ϕ* = 0.25 and under hybrid speciation at *ϕ* = 1. Both reflect lost lineages (see also Section 4): when the lineages that separated two reticulations are lost, the reticulations become adjacent, and when a lineage that donated genetic material is lost, this can create a shortcut (and hence, a possible proper shortcut). Yet proper shortcuts almost never occur on their own: of the 17,268 networks with a proper shortcut, only 25 have no near reticulations, so allowing proper shortcuts alone would add hardly any networks to *ℋ*.

### 3.4 Empirical example: Puerto Rican *Anolis* lizards

To illustrate the benefits of inference within the class *ℋ* over classes previously known to be identifiable, we reanalyzed the data of Wogan et al. (2023) on the 10 Puerto Rican *Anolis* lizard species, a classic example of adaptive radiation (Losos et al. 1998). Using `SNaQ` v1.0 (Solís-Lemus and Ané 2016), which only searches level-1 networks, they inferred a level-1 network with three reticulations from qCFs (Figure 10(a)). We inferred a network from the same qCFs with `SNaQ` v2.0 (Kolbow et al. 2026a), a recent extension that allows users to restrict the search to any class of networks, in our case *ℋ* (see Section 2 for details). The composite likelihood score improved substantially when increasing the maximum number of reticulations up to three, but only slightly with a fourth reticulation, which moreover strongly lowered the bootstrap support of the edges, and allowing more than four reticulations did not improve the score further. Following the slope heuristic, we therefore selected the network with three reticulations (Figure 10(b)), the same number as Wogan et al. (2023).

**Figure 10:**
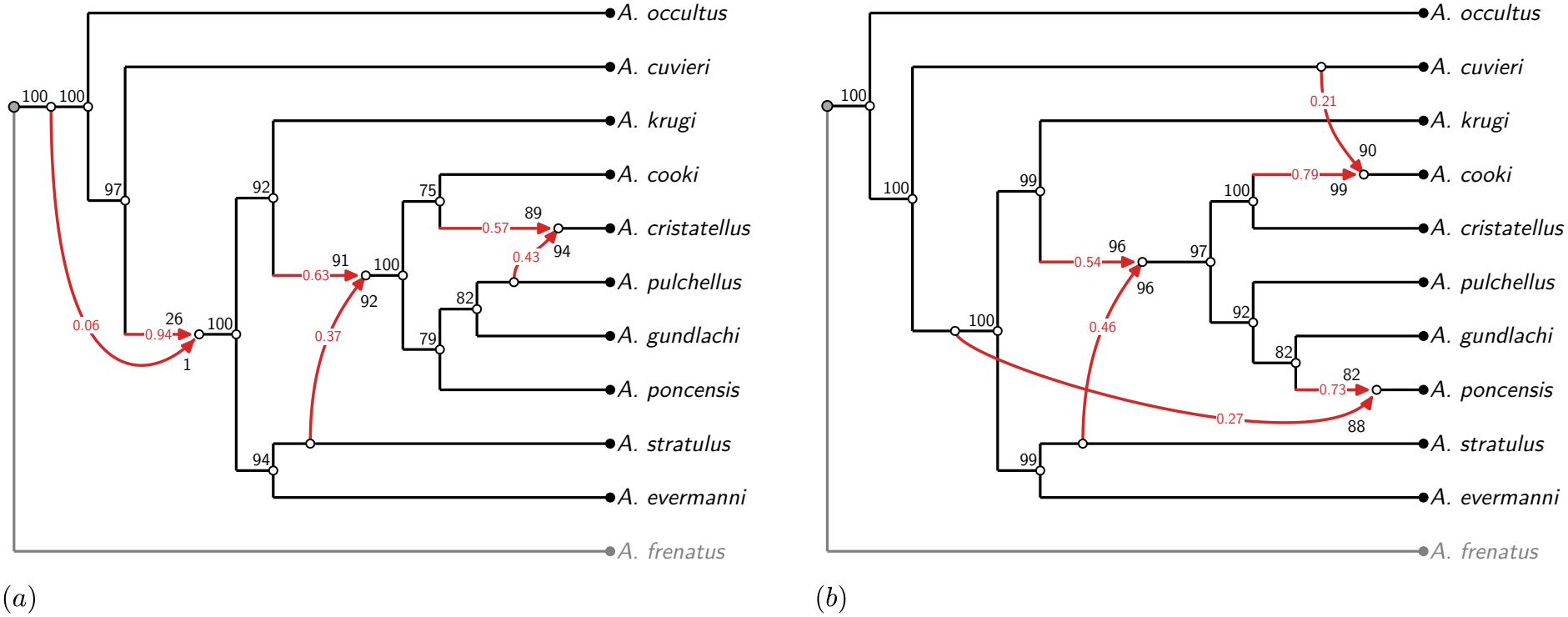
Two phylogenetic networks for the 10 Puerto Rican *Anolis* species, rooted on the outgroup *A. frenatus*. Reticulation edges are shown in red, labeled with their inheritance probabilities *γ* in red; black values are bootstrap support (%). (a) The network of Wogan et al. (2023), inferred with `SNaQ` v1.0, which searches only level-1 networks. (b) The network inferred with `SNaQ` v2.0, with the search restricted to networks in *ℋ*; it is level-3 and not galled.

Our network shares the ancestral reticulation of Wogan et al. (2023): the clade of *A. cooki, A. cristatellus, A. gundlachi, A. poncensis* and *A. pulchellus* has a hybrid origin from the *A. krugi* lineage (*γ* = 0.54) and the *A. stratulus* lineage (*γ* = 0.46), with bootstrap support of 96% for both edges, against 91% and 92% in their network. Their other two reticulations, a hybrid origin of *A. cristatellus* and gene flow into the stem of the cristatellus series, are absent from our network. The latter has *γ* = 0.06 and bootstrap support of only 1%. This may reflect gene flow from deep lineages that a level-1 network cannot place, since there every reticulation needs an isolated cycle. Our network instead contains reticulations into *A. cooki*, which receives 21% of its genome from the *A. cuvieri* lineage, and into *A. poncensis*, which receives 27% from the stem lineage of the cristatellus series. Both agree with the *f*-branch statistics of Wogan et al. (2023), in which these two species share an excess of alleles with other lineages, and all reticulation edges in our network have bootstrap support of at least 82%. The tree backbone of our network agrees with that of Wogan et al. (2023), except that *A. gundlachi* is sister to *A. poncensis* instead of *A. pulchellus*, and it has higher support overall. Our network also fits the data considerably better. With its branch lengths and inheritance probabilities optimized on the same qCFs, the network of Wogan et al. (2023) has a negative log composite likelihood of 99.95, against 67.07 for our network (lower is better).

The inferred network also illustrates our theoretical results. With three reticulations in a single blob, it is level-3, and it is not galled. For example, *A. cooki* receives genetic material from the *A. cuvieri* lineage and from the *A. cristatellus* lineage. The latter descends from another reticulation, ancestral to both, so tracing the two parent lineages back to a common ancestor requires passing through this ancestral reticulation. The network thus lies outside all classes previously studied for identifiability. It does lie in *ℋ*, and shows that *ℋ* can allow shortcuts: the two parents of the reticulation into *A. poncensis* have an ancestor–descendant relationship in the rooting shown, so one of its reticulation edges is a shortcut. This shortcut is not proper, however, since there is a rooting of the corresponding semi-directed network in which the edge is not a shortcut.

Restricting the search to *ℋ* also matters for the reliability of the inference. In general, networks cannot be distinguished by their qCFs: distinct networks may have the same qCFs. So, if every network is allowed, no method based on qCFs, including `SNaQ`, can be *statistically consistent*, meaning that it recovers the true network as the amount of data grows. For level-1 networks, the search space of SNaQ v1.0, strong identifiability results exist from qCFs under NMSC (Allman et al. 2024; Baños 2019; Solís-Lemus and Ané 2016), and our results extend this guarantee to *ℋ*. As our network has no 4-cycles, it is generically identifiable from qCFs under NMSC (Theorem 3.3(b)): no other network in *ℋ* gives the same qCFs. By restricting the search to *ℋ*, we thus search a space in which, given exact qCFs, a single network fits the data. Note that this is only a first prerequisite, and does not alone make `SNaQ` statistically consistent: for example, its heuristic search may get stuck in a local optimum, and it is unknown whether its search moves connect all networks in *ℋ*. Our analysis is therefore an illustration, and not a definitive estimate of the history of the *Anolis* radiation.

## 4 Discussion

We showed that semi-directed networks in *ℋ* are identifiable from quartet concordance factors under the displayed tree and the network multispecies coalescent models, and from site pattern frequencies under the JC and K2P models. In simulations under a birth-death-hybridization process, almost all simulated networks lie in *ℋ* when reticulation is rare and extinction low. The fraction of simulated networks that are contained in *ℋ* decreases with growing reticulation or extinction rate and with increased numbers of taxa. Nevertheless, the prevalence of *ℋ* is consistently much larger than of the class of level-1 networks, for all considered parameter choices. For Puerto Rican *Anolis* lizards, a network search restricted to *ℋ* found a network outside all classes previously studied for identifiability, which fits the data better than the level-1 network of Wogan et al. (2023).

Our class *ℋ* imposes no restriction on the number of reticulations or on the “shape” of the network. More formally, it excludes no *generator* of the network (Gambette et al. 2009), which is the underlying structure of the network that remains when deleting all leaves and then suppressing nodes with precisely two incident edges. Instead, all conditions of our class express that each reticulation must carry its own evidence in the data. First, nearby reticulations must be separated by sufficiently many speciation events. This ensures that at least two sampled taxa descend from these events without passing through further reticulations, so that these taxa carry information about the network configuration around the two reticulations. Without them, the signals of the two reticulations in the data become intertwined and may be hard to separate. Figure 7 confirms that two distinct networks satisfying only our condition on near reticulations can display the same quartets, so that some additional assumption is necessary in our setting. Second, therefore, our class disallows proper shortcuts, so that every reticulation is interpretable as merging coexisting populations. In our simulations, this assumption is hardly restrictive on its own: almost all networks with a proper shortcut also contain near reticulations.

Both conditions may fail when some lineages are missing from the data because they were not sampled or went extinct, so-called ghost lineages (Ottenburghs 2020; Tricou et al. 2022). For example, gene flow from a ghost lineage that split off from an ancestor of the recipient may look like gene flow from that ancestor into its own descendant. Hence, undersampling or scenarios with high extinction may lead to identifiability issues. This is also supported by our simulations: with high extinction, near reticulations and proper shortcuts become more common. It would be interesting to see for which groups of organisms our conditions hold in practice.

Since our results only rely on information on four taxa at a time, they provide a theoretical foundation for quartet-based network inference within *ℋ*: a class large enough to contain networks of any shape, and small enough to guarantee identifiability. Two challenges remain. First, identifiability is a first prerequisite: it guarantees that a network can be recovered in principle, given infinite data, that is, if the distributions generating the data can be inferred exactly. How much data suffices to do so is an important question for further work, which has so far only been investigated for level-1 (Frohn et al. 2026; Warnow et al. 2025). For example, reticulations with small inheritance probabilities, or short branches between nearby reticulations, will possibly require the most data. Second, statistically consistent inference also calls for an algorithm that is guaranteed to find the correct network within *ℋ*, which is a natural next step for method development. Our analysis of the *Anolis* data suggests that this is a promising direction: already with a heuristic search, restricting to *ℋ* yielded a network that is well supported by the data.

## Data availability statement

Code and data for the simulations, the empirical analysis and the verification that the networks in Figure 7 are quartet-consistent are available on Zenodo at https://doi.org/10.5281/zenodo.25282086. The *Anolis* data are from Wogan et al. (2023).

## A Additional definitions

This appendix gives the definitions and notation used in the proofs in Sections B and C. It contains formal versions of the notions that were introduced informally in the main text, and further notions that are only needed in the proofs.

### Graphs

A *mixed multi-graph* may contain directed, undirected and parallel edges. We write (*u, v*) for an edge directed from *u* to *v*, in which case *u* is a *parent* of *v* and *v* a *child* of *u*, and {*u, v*} for an undirected edge. The *degree* of a node is its number of incident edges, and its *in-degree* and *out-degree* are its numbers of incoming and outgoing directed edges. Paths and cycles are taken in the underlying undirected multi-graph, obtained by ignoring edge directions. That is, a *path* is a sequence of distinct nodes in which consecutive nodes are joined by distinct edges, in either direction. A *cycle* is a cyclic sequence of distinct nodes with the same property. For *k* ≥ 2, a *k-cycle* is a cycle with exactly *k* nodes. A *directed path* from *u* to *v* is a path whose edges are all directed away from *u*. We call *u* an *ancestor* of *v* if there is a directed path from *u* to *v*, in which case *v* is a *descendant* of *u. Suppressing* a degree two node *v* that is incident to at most one directed edge, with neighbours *u* and *w*, replaces *v* and its incident edges by a single edge between *u* and *w*, which is directed in the same direction as that directed edge, if there is one.

### Phylogenetic networks, subnetworks, and quartets

Recall that the leaves of a rooted network *N* ^+^ on *X* or semi-directed network *N* on *X* are in bijection with *X*. Hence, with a slight abuse of notation, we identify *X* with the leaf set of the network *N* ^+^ or *N*. We call a leaf of *N* a *reticulation leaf* if it is adjacent to a reticulation of *N*.

In a rooted network *N* ^+^ on *X*, the lowest common ancestors of two leaves *x*_1_, *x*_2_ ∈ *X* lie on paths from *x*_1_ to *x*_2_ that first go up, against the edge directions, and then down, along the edge directions. In a semi-directed network *N* on *X*, these correspond to the following type of paths: an *up-down path* between two leaves *x*_1_, *x*_2_ ∈ *X* of *N* is a path from *x*_1_ to *x*_2_ that first traverses edges that are undirected or directed towards *x*_1_, and then edges that are undirected or directed towards *x*_2_. For *Y* ⊆ *X* with |*Y* | ≥ 2, the *subnetwork of N induced by Y* is the semi-directed network *N* |_*Y*_ obtained from *N* by taking the union of all up-down paths between leaves in *Y*, followed by exhaustively suppressing all degree two nodes (see Figure 5 for examples). For *Z* ⊆ *X* with |*X* \ *Z*| ≥ 2 we abbreviate *N* − *Z* := *N* |_*X\Z*_, and for *x* ∈ *X* we write *N* − *x* := *N* − {*x*}.

For a set of quartets *Q* with leaves in *X* and *Y* ⊆ *X*, we write *Q*|_*Y*_ for the set of quartets in *Q* with all four leaves in *Y*. Recall that we call a four-element set *Y* ⊆ *X* resolved, circular or full in a semi-directed network *N* on *X* if *N* displays one, two or three quartets on *Y*, respectively. In general, we also call a set of quartets on a four-element set *resolved, circular* or *full* if it contains one, two or three quartets, respectively. It is known that the displayed quartets of a semi-directed network *N* are exactly the trees displayed by its subnetworks on four taxa (which are necessarily quartet trees):

#### Proposition A.1

(Proposition A.1 (Frohn et al. 2026)). *Let N be a binary semi-directed network on X and let Y* ⊆ *X with* |*Y* | ≥ 2. *Then the trees displayed by N* |_*Y*_ *are exactly the trees T* |_*Y*_ *with T displayed by N. In particular, Q*(*N* |_*Y*_) = *Q*(*N*)|_*Y*_.

### Blobs, splits, and the tree-of-blobs

A *cut-edge* of a semi-directed network *N* on *X* is an edge whose deletion disconnects the underlying graph; it is *pendent* if it is incident to a leaf. A blob is *trivial* if it consists of a single node, and it is an *m-blob, m* ≥ 1, if it has exactly *m* cut-edges incident to it. Since we assume that all rooted networks are LSA networks, every 1-blob of a semi-directed network is a leaf. A *split A*|*B* of *X* is a bipartition of *X* into non-empty sets; it is a *cut-edge split* of *N* if some cut-edge of *N* separates the leaves in *A* from those in *B*. The *tree-of-blobs* of *N* is obtained by contracting every blob to a node and then suppressing all degree two nodes (see Figure 11).

**Figure 11:**
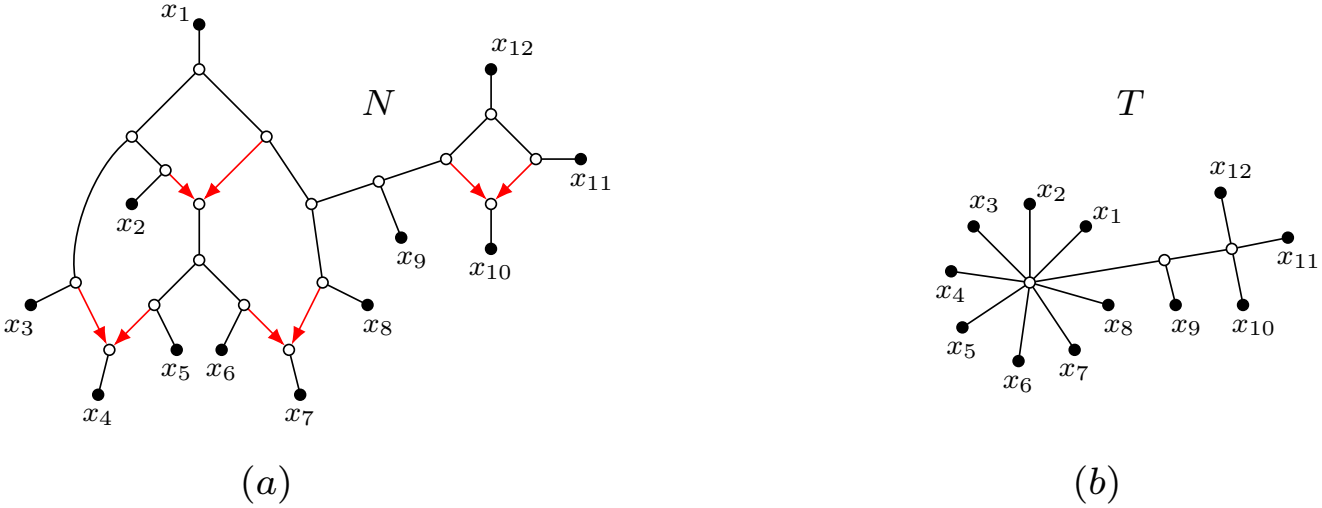
(a): The binary, semi-directed, phylogenetic network *N* on *X* = *{x*_1_, …, *x*_12_*}* from Figure 2. (b): The tree-of-blobs of *N*.

Recall that removing a non-leaf blob *B* from a semi-directed network *N* on *X* partitions *X* into the leaf sets *X*_1_, …, *X*_*m*_ of the resulting components. We defined the network induced by *B* as the simple network *N* (*B*) obtained from *N* by replacing, for each *i*, the component with leaf set *X*_*i*_ by a single leaf, labeled by the lexicographically smallest element *x*_*i*_ of *X*_*i*_. With the notation for subnetworks introduced above, this is equivalent to 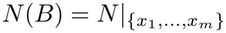. Since the leaf set of *N* (*B*) depends only on the partition 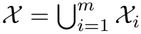, two networks with the same tree-of-blobs induce, at corresponding blobs, networks on the same leaf set.

## B Proofs of the combinatorial results

In this appendix, we prove our combinatorial main results, Theorem 3.1 and Corollary 3.2, following the outline of the proof sketch in Section 3. The proof is by induction on the number of leaves. Using the tree-of-blobs, we first reduce to simple networks. We then find a reticulation leaf that the two networks have in common, delete it, apply the induction hypothesis, and re-attach the leaf. In the first subsection, we collect structural properties of networks in *ℋ* that are needed for this. In the second, we show that *N*_1_ and *N*_2_ have a common reticulation leaf, and in the third that this leaf has to be attached at the same pair of edges in both networks. In the final subsection we combine these results.

### B.1 Structural properties of networks in *ℋ*

The central operation in our proofs is the deletion of a reticulation leaf. We first describe precisely how a network changes under this operation, and how it can be reversed.

Let *N*′ be a semi-directed network on *Y* ⊂ *X*. *Attaching* a new leaf *x* ∈ *X* \ *Y* at an edge *e* of *N*′ means subdividing *e* by a new node *p* and joining *p* to *x* by a new pendent edge. If *e* = (*w, r*) is directed, it is replaced by the undirected edge {*w, p*} and the directed edge (*p, r*), so that *p* is a tree node and *r* remains a reticulation. *Attaching x as a reticulation leaf* at two distinct edges *e* and *f* in *N*′ means subdividing *e* and *f* by nodes *p* and *q*, respectively, and inserting a reticulation node with parents *p* and *q*, and child *x* to obtain a semi-directed network *N*. If *N* arises from *N*′ in this way, we call {*e, f*} the *attachment pair* of *x* in *N*′, and we call both *e* and *f attachment edges*. See Figure 12(a) for an example.

**Figure 12:**
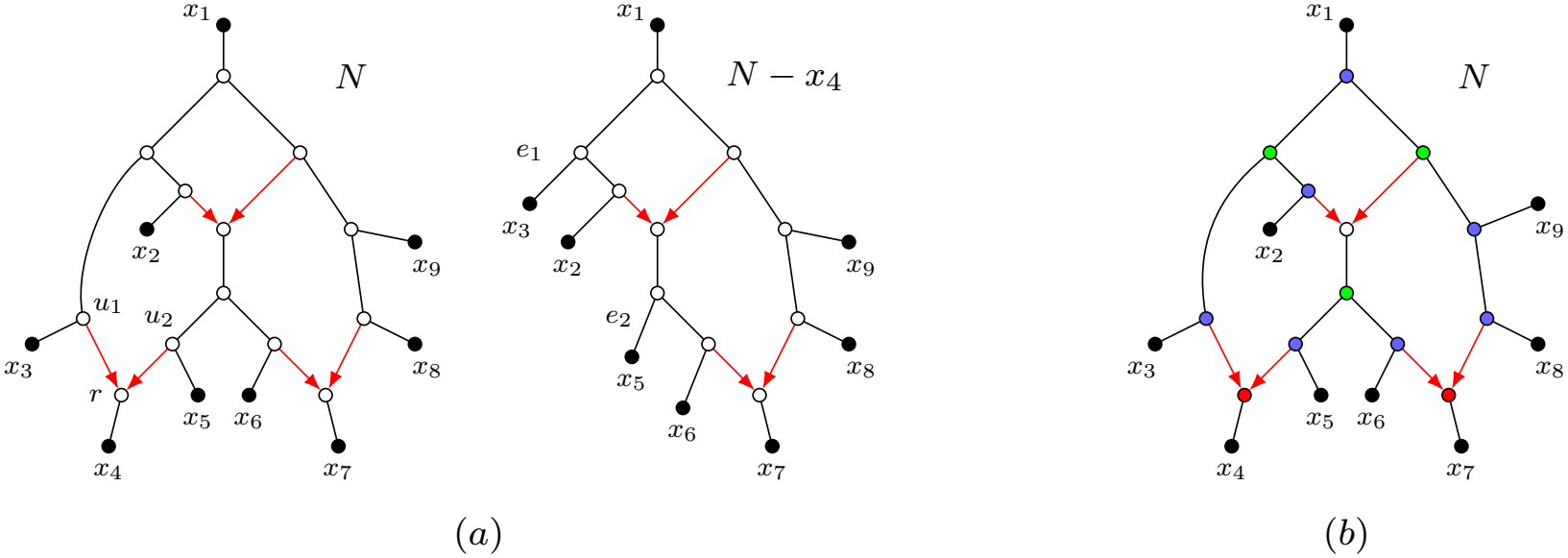
(a) A binary, semi-directed network *N* on *X* = *{x*_1_, …, *x*_9_*}* and the binary, semi-directed network *N − x*_4_. For *i ∈ {*1, 2*}*, the edge *e*_*i*_ of *N − x*_4_ is the edge created by suppressing the node *u*_*i*_ of *N* after deleting *x*_4_ and *r*. The pair *{e*_1_, *e*_2_*}* is the attachment pair of *x*_4_ in *N − x*_4_. (b) The nodes of the unique non-leaf blob of *N*, classified as sink nodes (red), chain nodes (blue), branch nodes (green) and a non-sink reticulation node (white).

#### Lemma B.1.

*Let N be a binary semi-directed network on X without stacked and near sibling reticulations, and let x* ∈ *X be a reticulation leaf whose parent r has distinct parents u*_1_ *and u*_2_. *Let N*′ := *N* − *x. Then*

i. *N*′ *is obtained from N by deleting x and r and suppressing each u*_*i*_; *and*
ii. *N is obtained from N*′ *by attaching x as a reticulation leaf with attachment pair* {*e*_1_, *e*_2_}, *where e*_*i*_ *is the edge in N*′ *created by suppressing u*_*i*_ *in N*.

*Proof*. Since *N* has no stacked reticulations, *u*_1_ and *u*_2_ are tree nodes. Let *M* be obtained from *N* by deleting *x* and *r* and suppressing each *u*_*i*_. We show that *M* = *N*′.

First, observe that *M* is a semi-directed network on *X* \ {*x*}. Indeed, a rooting of *N* induces an acyclic orientation of *M* in which every node keeps its type, except for the suppression of the *u*_*i*_. Consequently, every edge of *M* lies on some up-down path between two of its leaves, as *M* = *M* |_*X* \*{x}*_. Reinserting the suppressed *u*_*i*_ turns such a path into an up-down path of *N* between two leaves of *X* \ {*x*}. The edges incident to *r* in *N* (i.e., (*u*_1_, *r*), (*u*_2_, *r*) and {*r, x*}) do not lie on an up-down path between leaves in *X* \ {*x*}, because any such path has to have *x* as an endpoint. So, all edges of *N*, except for (*u*_1_, *r*), (*u*_2_, *r*) and {*r, x*}, lie on an up-down path in *N* between leaves in *X* \ {*x*}. Hence, *N* − *x* can be obtained from *N* by removing (*u*_1_, *r*), (*u*_2_, *r*) and {*r, x*}, and then suppressing the nodes of degree two, which are only the *u*_*i*_. In particular, *N* − *x* = *M*, and reversing the construction attaches *x* as a reticulation leaf at {*e*_1_, *e*_2_}, which are distinct since *u*_1_≠ *u*_2_, and *u*_1_ and *u*_2_ are not adjacent, as *r* is not near sibling with itself.

We now show that the class *ℋ* is closed under the two operations on which the proof of the main theorem rests: deleting a reticulation leaf, and passing to the network induced by a blob.

#### Lemma B.2.

*Let N* ∈ *ℋ. Then*,

a. *for every reticulation leaf x* ∈ *X of N, the network N* − *x lies in ℋ*.
b. *for every blob B of N, the network N* (*B*) *lies in ℋ*.

*Proof*. We will first prove (a) and then show that (b) is an immediate consequence of (a). (a) Let *r* be the reticulation adjacent to *x* in *N*, with parents *u*_1_, *u*_2_. By Lemma B.1, *N* − *x* arises from *N* by deleting *x* and *r* and suppressing each *u*_*i*_, its two remaining neighbours becoming joined by a new edge. In particular, the reticulations of *N* − *x* are those of *N* other than *r* (with the same parents), so *N* − *x* is still binary.

For properties (i) and (ii) of *ℋ*, suppose for contradiction that *N* − *x* contains a forbidden substructure: a stacked, sibling, near stacked or near sibling pair of reticulations, where a reticulation may possibly be paired with itself. Let *F* be one of the corresponding forbidden subgraphs of *N* − *x* shown in Figure 3. Observe that *F* must contain an edge *e* that was not present in *N*, otherwise *F* was also a forbidden subgraph of *N*, contradicting that *N* is in *ℋ*. Without loss of generality, assume that *e* was obtained by suppressing *u*_*i*_. The edge *e* can only be directed in *N* − *x* if *u*_*i*_ had an incident reticulation edge (*u*_*i*_, *h*) other than (*u*_*i*_, *r*) in *N*. But then *r* and *h* would be sibling reticulations in *N*, a contradiction. Thus, *e* is undirected in *N* − *x*, say *e* = {*v, w*}, implying that the two edges incident to *u*_*i*_ in *N* other than (*u*_*i*_, *r*) are undirected. The only undirected internal edges that can be part of a forbidden subgraph *F* are incident to the child of a reticulation if *F* is near stacked or incident to two distinct parents of reticulations if *F* is near sibling. In the first case, we may assume without loss of generality that *w* is a reticulation, meaning that *w* and *r* are a pair of near stacked reticulations in *N*. In the second case, we may assume that *w* is the parent of a reticulation *h* in *N* − *x*. Then, *h* and *r* are a pair of near sibling reticulations in *N*. Note also that *e* cannot be a cut-edge of *N* − *x*, otherwise the forbidden subgraph *F* would not be part of one blob. This implies that *h* and *r* or *w* and *r* are indeed in the same blob in *N*. So, *N* has a pair of near stacked or near sibling reticulations, contradicting *N* ∈ *ℋ*.

For property (iii) of *ℋ*, let *e* = (*u, h*) be a reticulation edge of *N*′ = *N* − *x*, lying in a blob *B*′ of *N*′, and let *v* be the other parent of *h*. Note that *h* ≠ *r*. We will prove that *N*′(*B*′) has a rooting in which *e* is not a shortcut. The edge *e* is not created by the suppression of a *u*_*i*_, since a reticulation child of *u*_*i*_ other than *r* would be a sibling of *r*. So, *e* is also a reticulation edge of *N* in a blob *B* ⊇ *B*′ (up to suppression). Moreover, since *N* ∈ *ℋ*, there is a rooting *N* (*B*)^+^ of *N* (*B*) in which *e* is not a shortcut. If *r* ∉ *V* (*B*), then deleting *x* from *N* leaves *B* untouched by Lemma B.1, so *N* (*B*) = *N*′(*B*′) and we are done.

So, suppose that *r* ∈ *V* (*B*) and observe that *N*′(*B*′) = (*N* (*B*) − *x*)(*B*′) and that by Lemma B.1 the network *N* (*B*) − *x* arises from *N* (*B*) by deleting *x* and *r* and suppressing *u*_1_ and *u*_2_. Let *ρ* be the root of *N* (*B*)^+^. We first create a rooting of *N* (*B*) − *x* which does not contain a directed path from *u* to *h*. If *ρ* subdivides neither edge (*u*_1_, *r*) nor (*u*_2_, *r*), then *ρ* subdivides an edge *e*′ in *N* (*B*) which is unaffected by the deletion of *x* (up to edge subdivisions). This means, we can subdivide *e*′ to obtain a rooting of *N* (*B*) − *x* whose directed paths form a subset of the directed paths in *N* (*B*)^+^. If *ρ* subdivides edge (*u*_*i*_, *r*), its children in *N* (*B*)^+^ are *u*_*i*_ and *r*. Then, we can reinsert *u*_*i*_ in *N* (*B*) − *x* as the root of a rooting of *N* (*B*) − *x*. Again, the directed paths in the rooting form a subset of the directed paths in *N* (*B*)^+^. In either case the rooting of *N* (*B*) − *x* has no directed path from *u* to *h* because (*u, h*) is not a shortcut in *N* (*B*)^+^.

Thus, in the rooting *N*′(*B*′)^+^ of *N*′(*B*′) = (*N* (*B*) − *x*)(*B*′) that is consistent with this rooting of *N* (*B*) − *x* (by contracting all parts of the graph not in *B*′ to single leaves), *e* is not a shortcut, as desired.

(b) Passing to *N* (*B*) replaces each component connected to *B* through a cut-edge by a leaf and changes nothing inside *B*. The forbidden subgraphs in Figure 3 can only occur within a blob, implying that *N* (*B*) lies in *ℋ* if *N* does.

To find reticulation leaves that can be deleted in a controlled way, we next study the structure of a single blob *B* of a binary, semi-directed network *N* on *X* (not necessarily in *ℋ*). We call a reticulation *v* of *N* in *B* a *sink node* of *B* if it is incident to a cut-edge, i.e., the child of *v* does not lie in *B*. We call a tree node of *B* a *chain node* if it is incident to a cut-edge, and a *branch node* otherwise. A path in *B* is a *chain* if each of its internal nodes is a chain node; a path with no internal nodes is also a chain. The *length* of a chain is its number of internal nodes. Observe that if *N* is simple, chain nodes are adjacent to leaves, and the length of a chain is the number of leaves hanging off it. See Figure 12(b) for an example of this classification.

The following counting argument relates the numbers of reticulations, sink nodes and branch nodes of a blob.

#### Lemma B.3.

*Let B be a blob of a binary, semi-directed network with n*_0_ *sink nodes in B and b branch nodes in B. If B contains k* ≥ 1 *reticulations, then n*_0_ ≥ 1 *and b* = *k* + *n*_0_ − 2.

*Proof*. Since the statement concerns *B* only, we may replace *N* by *N* (*B*) and assume that *N* is simple. Let *G* be the graph obtained from *B* by deleting one incoming edge at each of its *k* reticulations. Then, *G* is a spanning tree of *B*. Therefore, |*E*(*G*)| = |*V* (*G*)| − 1, so |*E*(*B*)| = |*V* (*B*)| + *k* − 1. For a node *u* ∈ *V* (*B*), let *d*_*B*_(*u*) be the number of edges incident to *u* in *B*. By summing degrees, we obtain

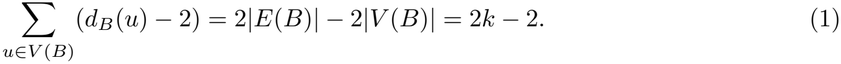

Sink and chain nodes contribute 0 to the left hand side, whereas all other nodes (the branch nodes and non-sink reticulation nodes) contribute 1 to the left hand side. Since there are *k* − *n*_0_ non-sink reticulation nodes, it follows that there are *k* + *n*_0_ − 2 branch nodes.

We now show *n*_0_ ≥ 1. It again suffices to show that simple networks with at least one reticulation have at least one reticulation leaf. For networks without parallel edges this was shown in Lemma 5.3 of (Brits et al. 2026), relying on a characterization of semi-directed networks from (Holtgrefe et al. 2026). If *N* does have parallel edges, let *N*′ be obtained from *N* by subdividing, for each pair of parallel reticulation edges, one of those edges and attaching a new leaf. Then, *N*′ is simple with no parallel edges, so again, it has a reticulation leaf. That leaf is not one of the new ones, as the new leaves have a tree node as a parent. Thus, this leaf was a child of a reticulation in *N* and we get *n*_0_ ≥ 1.

As a first consequence, simple networks in *ℋ* on few leaves can have only restricted topologies, which provides the base case of our induction.

#### Lemma B.4.

*Let N be a binary, simple, semi-directed network on X without near reticulations*.

a. *If* |*X* | ≤ 3, *then N is a phylogenetic tree and N* ∈ *ℋ*.
b. *If* |*X* | = 4, *then N is a 4-sunlet and N* ∈ *ℋ*.

*Proof*. Let *B* be the unique non-leaf blob of *N* and let *k* be the number of reticulations in *B*. Write *n*_0_ for the number of sink nodes in *B, c* for the number of chain nodes in *B*, and *b* for the number of branch nodes in *B*. The only nodes in *B* that are adjacent to leaves are the chain nodes and sink nodes, so |*X* | = *n*_0_ + *c*. Suppose *k* ≥ 1, then by Lemma B.3, *b* = *k* + *n*_0_ − 2, and hence *B* has *c* + *k* + *n*_0_ − 2 = |*X* | + *k* − 2 tree nodes. The *k* reticulations each have two adjacent tree nodes. All of them are pairwise distinct, otherwise two reticulations would be siblings or stacked. So, 2*k* ≤ |*X* | + *k* − 2. That is, if *k* ≥ 1,

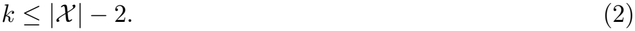

a. Assume |*X* | ≤ 3. Then, by Eq. (2), *k* ≤ 1. If *k* = 1, *B* must be a 3-cycle with a single reticulation, which contradicts *N* having no near siblings. So, *k* = 0, implying that *N* is a tree. Clearly, *N* ∈ *ℋ*.
b. Assume |*X* | = 4. A binary, unrooted phylogenetic tree on four leaves is not simple, so *k* ≥ 1. By Eq. (2), *k* ≤ 2. So, suppose for contradiction that *k* = 2. Then, *k* + *b* + *c* = *k* +(*k* + *n*_0_ − 2) +(|*X* |− *n*_0_) = 6. It can readily be checked that any blob with 6 nodes of which two are reticulation nodes has a pair of stacked, near stacked, sibling, or near sibling reticulations, contradicting that *N* has no near reticulations. So, *k* = 1, showing that *N* is a 4-sunlet, which is in *ℋ*.

#### Corollary B.5.

*Let N be a binary, semi-directed network without near reticulations. Then, N has no* 2*-blobs*.

*Proof*. Suppose for contradiction that *N* has a 2-blob *B*. Then *N* (*B*) is a simple network on two leaves without near reticulations, so it is a tree by Lemma B.4(a). Hence *B* contains no reticulation, and so it is a single degree-2 node, a contradiction.

### B.2 Finding a common reticulation leaf

To apply induction in our main proof, we need to delete a leaf from both networks and to re-attach it afterwards. This is possible for a reticulation leaf that the two networks have in common. In this subsection, we show that such a leaf always exists for two weakly quartet-consistent simple networks without near reticulations (Lemma B.10).

We first observe that weak quartet-consistency already determines the tree-of-blobs. This follows almost directly from (Frohn et al. 2025; Rhodes et al. 2025). Similar results have appeared in (Allman et al. 2023; Huber et al. 2025; Rhodes et al. 2026).

#### Proposition B.6.

*Let N*_1_ *and N*_2_ *be binary semi-directed networks on X*. *If N*_1_ *and N*_2_ *are weakly quartet-consistent, then they have the same tree-of-blobs*.

*Proof*. Suppressing parallel edges and 2-blobs changes neither the displayed quartets (see Observation S2.1 in the Supplementary Material) nor the tree-of-blobs. So we may assume that *N*_1_ and *N*_2_ have no parallel edges and no 2-blobs, as in (Frohn et al. 2025). For *Y* = {*a, b, c, d*} ⊆ *X*, {*a, b*}|{*c, d*} is a cut-edge split of the subnetwork *N*_*i*_|_*Y*_ if and only if *Q*(*N*_*i*_)|_*Y*_ = {*ab*|*cd*} (Rhodes et al. 2025, Lemma 5.1). As *N*_1_ and *N*_2_ are weakly quartet-consistent, their subnetworks on four leaves therefore have the same cut-edge splits. Hence *N*_1_ and *N*_2_ have the same tree-of-blobs (Frohn et al. 2025, Lemma 1).

Next, we show that every simple network without near reticulations and with at least two reticulations contains one of two structures around a reticulation leaf, illustrated in Figure 13. Its proof relies on Lemma B.3.

**Figure 13:**
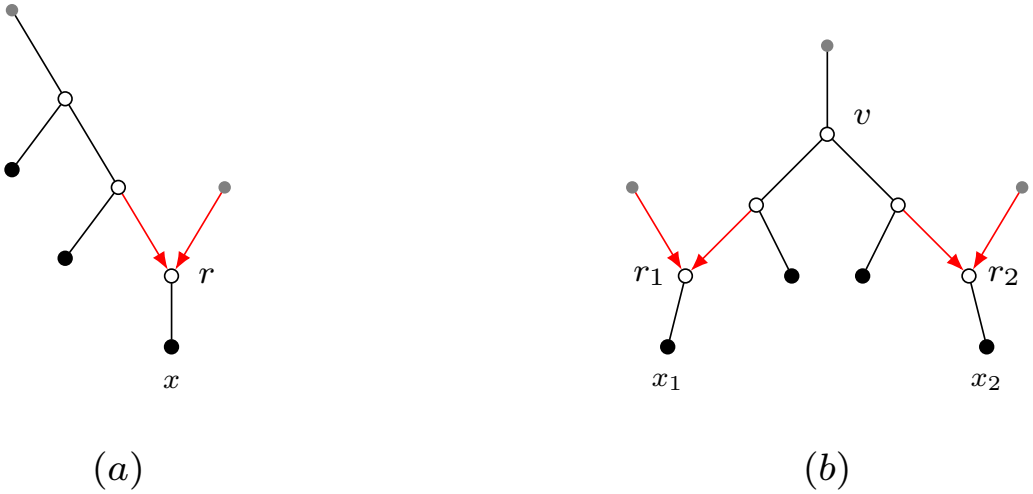
The two structures of Lemma B.7. (a) Case (i): a reticulation leaf *x* with parent *r*, and a chain of length at least two ending at *r*. (b) Case (ii): two reticulation leaves *x*_1_ and *x*_2_ with parents *r*_1_ and *r*_2_, a branch node *v*, and internally disjoint chains of length one from *v* to *r*_1_ and to *r*_2_.

#### Lemma B.7.

*Let N be a binary, simple, semi-directed network on X with at least two reticulations and without near reticulations. Then at least one of the following holds*.

i. *There are a reticulation leaf x with parent r and a chain of length at least two ending at r*.
ii. *There are two distinct reticulation leaves x*_1_, *x*_2_ *with parents r*_1_, *r*_2_, *respectively, a branch node v, and internally disjoint chains of length one from v to r*_1_ *and to r*_2_.

*Proof*. Let *B* be the unique *m*-blob, *m* ≥ 3, of *N* and let *k* ≥ 2 be the number of reticulations. By Lemma B.3, exactly *k* + *n*_0_ − 2 ≥ *k* − 1 ≥ 1 branch nodes exist. Since *N* has at least one branch node, it must have a branch node *v* with no other branch nodes descendant from it. Moreover, since *v* is also a tree node with *d*_*B*_(*v*) = 3, it has at least two children *u*_1_, *u*_2_ in *B*.

Since there are no branch nodes lower than *v*, descending from one of the *u*_*i*_ using edges in *B* produces a path *P*_*i*_ of chain nodes and reticulation nodes, ending at a sink node *r* of *B*. If one of these paths starting at a *u*_*i*_ contains a reticulation other than the sink node, let *g* be the last non-sink reticulation node on it. Then, the part of the path *P*_*i*_ from *g* to *r* is a chain. Moreover, *N* contains no stacked reticulations and no near stacked reticulations. Hence, this chain must be of length at least two and (i) holds.

So, suppose that neither *P*_1_ nor *P*_2_ contain a reticulation before their respective (not necessarily distinct) sink nodes *r*_1_ and *r*_2_. Then, we have a chain from *v* to *r*_1_ and from *v* to *r*_2_. Moreover, these paths are internally disjoint, since a chain node has only a single incoming edge in *B*.

First suppose *r*_1_≠ *r*_2_. Then, if one of the chains has at least two internal nodes, (i) holds. If not, then each of the two paths must have exactly one internal node, otherwise *r*_1_ and *r*_2_ would be sibling or near sibling reticulations, contradicting that *N* has no near reticulations. So, (ii) holds.

If instead *r*_1_ = *r*_2_, the two chains together with the two reticulation edges entering *r*_1_ form a cycle *C*. Since *B* is 2-edge connected and it contains a reticulation unequal to *r*_1_, at least two edges incident to *C* are not pendent edges. These edges must be incident to *v*, otherwise they would contradict *r*_1_ being a sink node or the other nodes on *C* being chain nodes. But then, *v* would not be binary: a contradiction.

To find a common reticulation leaf, we use the following two lemmas. The first shows that deleting a leaf from a simple network can only destroy simplicity if this leaf is a reticulation leaf. The second shows that deleting a leaf does not create new reticulation leaves, so that every reticulation leaf of the smaller network is also one of the original network.

#### Lemma B.8.

*Let N be a binary, simple, semi-directed network on X and let x* ∈ *X*. *If N* − *x is not simple, then x is a reticulation leaf of N*.

*Proof*. We prove the contrapositive, so assume *x* is not a reticulation leaf of *N*. Let *v* be the parent of *x*, a tree node, and let *N*′ be the graph obtained from *N* by removing *x*, its incident edge, and *v* suppressed. Then, *N*′ is a semi-directed network on *X* \ {*x*}, since *N* has a rooting whose root does not subdivide {*v, x*}, and this root also induces a rooting of *N*′. So, every edge of *N*′ lies on some up-down path of *N*′ between two of its leaves. Reinserting *v* turns those into up-down paths of *N* between leaves in *X* \ {*x*}. Conversely, {*v, x*} is the only edge of *N* not on any such up-down path. Hence, *N*′ = *N* − *x*. The construction of *N*′ maintains that it is simple, which proves the lemma.

#### Lemma B.9.

*Let N be a binary, simple, semi-directed network on X and let x* ∈ *X*. *If N has no near reticulations, then every reticulation leaf of N* − *x is a reticulation leaf of N*.

*Proof*. Let *y* be a reticulation leaf of *N* − *x* with parent *w*. Suppressing a node changes no other node’s type, so *w* is a reticulation of *N*. It suffices to show that *w* is the parent of *y* in *N*. So suppose that the parent *t* of *y* in *N* is not *w*. Then, *t* is suppressed in forming *N* − *x*, meaning that *t* is adjacent to *w* in *N*. If *x* is not a reticulation leaf of *N*, then by the proof of Lemma B.8, the only suppressed node is the parent of *x*. So, *t* is adjacent to *x, y* and *w* in *N*. But then, the edge between *t* and *w* is a non-pendent cut-edge of *N*, contradicting that *N* is simple.

If *x* is a reticulation leaf of *N*, with reticulation *r*, then by Lemma B.1 the only suppressed nodes are the two parents of *r*. So, *t* is a parent of *r* in *N*. Then, *t* is adjacent to *r, w* and *y* in *N*, and *r* and *w* are near stacked reticulations in *N* : a contradiction.

We can now find a common reticulation leaf. For a semi-directed network *N* on *X*, we call a set *Z* ⊆ *X*, with |*X* \ *Z*| ≥ 2, *reducible* in *N* if *N* − *Z* is not simple.

#### Lemma B.10.

*Let N*_1_ *and N*_2_ *be binary, simple, semi-directed networks on X without near reticulations*, |*X*| ≥ 5. *If N*_1_ *and N*_2_ *are weakly quartet-consistent, and N*_1_ *has at least one reticulation, then some x* ∈ X *is a reticulation leaf of both N*_1_ *and N*_2_.

*Proof*. We first show that a set *Z* ⊆ *X* is reducible in *N*_1_ if and only if it is reducible in *N*_2_. By symmetry, it suffices to show one direction. So let *Z* be reducible in *N*_1_, that is, *N*_1_ − *Z* is not simple. By Proposition A.1, *N*_1_ − *Z* and *N*_2_ − *Z* are again weakly quartet-consistent, so they have the same tree-of-blobs by Proposition B.6. A network is not simple precisely when its tree-of-blobs has at least two internal nodes, so *N*_2_ − *Z* is not simple either. Hence *Z* is reducible in *N*_2_. We now exhibit a reducible set *Z* of reticulation leaves of *N*_1_ with |*Z*| ≤ 2.

If *N*_1_ has exactly one reticulation, it has exactly one non-leaf blob, which is a *k*-cycle, *k* ≥ 5, and it has a reticulation leaf *x* ∈ *X*. Then, *N*_1_ − *x* is an unrooted phylogenetic tree on *k* − 1 ≥ 4 leaves and therefore not simple. Hence, *Z* = {*x*} is reducible in *N*_1_. Otherwise, if *N*_1_ has at least two reticulations, apply exactly one of the two cases in Lemma B.7. See again Figure 13 for an illustration of the two cases. If case (i) holds, then in *N*_1_ there exists a chain *P* of length at least two ending at a reticulation *r* that is a parent of a leaf *x* ∈ *X*. Each of its chain nodes is adjacent to a leaf. By Lemma B.1, *N*_1_ − *x* can be obtained by deleting *x* and *r* and suppressing the parents of *r*. Then, in *N*_1_ − *x*, the chain *P* becomes a subtree with at least two leaves whose incident edges are adjacent to a cut-edge of *N*_1_ − *x*. So, *N*_1_ – *x* is not simple. Hence, *Z* = {*x*} is reducible.

If case (ii) holds, then there exists a branch node *v* with children *w*_1_, *w*_2_ such that each *w*_*i*_ is a tree node with children *y*_*i*_ and *r*_*i*_ where *y*_*i*_ is a leaf and *r*_*i*_ is a reticulation with leaf *x*_*i*_ as its child. Then, by Lemma B.1, *N*_1_ − {*x*_1_, *x*_2_} is obtained from *N*_1_ by removing *x*_1_, *x*_2_, removing *r*_1_, *r*_2_, and suppressing the parents of *r*_1_, *r*_2_, including *w*_1_, *w*_2_. As a result, *y*_1_ and *y*_2_ become adjacent to *v*. The edge incident to *v* but neither to *y*_1_ nor to *y*_2_ becomes a cut-edge because *v* is a branch node. Hence, *N*_1_ − {*x*_1_, *x*_2_} is not simple. Thus, *Z* = {*x*_1_, *x*_2_} is reducible.

Now, choose *Z*′ to be a minimal reducible set of *N*_1_. By the above, |*Z*′| ≤ 2 and *Z*′ is also reducible in *N*_2_. If *Z*′ = {*x*}, by Lemma B.8, *x* is a reticulation leaf in both *N*_1_ and *N*_2_. If *Z*′ = {*x*_1_, *x*_2_}, *N*_*i*_ − *x*_2_ is simple by the minimality of *Z*′, while *N*_*i*_ − {*x*_1_, *x*_2_} = (*N*_*i*_ − *x*_2_) − *x*_1_ is not simple. So, *x*_1_ is a reticulation leaf of *N*_*i*_ − *x*_2_ by Lemma B.8, and hence also of *N*_*i*_ by Lemma B.9.

### B.3 Re-attaching a common reticulation leaf

Let *x* be a common reticulation leaf of two weakly quartet-consistent, simple networks *N*_1_ and *N*_2_ in *ℋ*, which exists by Lemma B.10. By Lemma B.1, each *N*_*i*_ is obtained from *N*_*i*_ − *x* by attaching *x* at its attachment pair. To re-attach *x* in the induction step, we show that weak quartet-consistency forces *x* to be attached at the same pair of edges in both networks (Lemma B.13). The difficulty lies in 4-cycles, whose orientation is not determined by the displayed quartets.

We say that a reticulation leaf of a semi-directed network *N hangs off a 4-cycle* if its parent lies on a 4-cycle. For example, in the semi-directed network *N* of Figure 2(b), the reticulation leaf *x*_10_ hangs off a 4-cycle. The following two lemmas deal with 4-cycles: the first shows that if all other reticulation leaves hang off 4-cycles, then *x* is attached at pendent edges, and the second shows that deleting *x* creates no new 4-cycles. We say that a subtree *T* of a rooted network *N* ^+^ *hangs below* a node *v* in *N* ^+^ if *v* is an ancestor of all nodes in *T*.

#### Lemma B.11.

*Let N be a simple network in ℋ on X, and let x* ∈ *X be a reticulation leaf of N such that every other reticulation leaf hangs off a 4-cycle. Then the attachment pair of x in N* − *x consists of two pendent edges*.

*Proof*. Let *r* be the reticulation node above *x* and let *u*_1_, *u*_2_ be its parents. By Lemma B.1, the attachment edges are the edges created by suppressing *u*_1_ and *u*_2_. It suffices to show that *u*_1_ and *u*_2_ are adjacent to a leaf in *N*, since in *N* − *x* each attachment edge of *x* would then be the pendent edge to a leaf. By symmetry, we only treat *u*_1_.

Suppose for contradiction that *u*_1_ is not adjacent to a leaf in *N*. Let *N* ^+^ be any rooting of *N*. Since *u*_1_ is not a reticulation node, at most one incident edge of *u*_1_ is directed towards *u*_1_. In other words, *u*_1_ has a child *c*≠ *r* in *N* ^+^ that is not a leaf.

We claim that *c* is an ancestor of *r* in *N* ^+^. Let *D* consist of *c* and its descendants. If *D* contains no reticulation, then every node of *D* other than *c* would be a tree node. Then, *D* would form a subtree hanging below *c* (with at least two leaves, otherwise *c* would be a leaf), meaning that {*u*_1_, *c*} is a non-pendent cut-edge, contradicting *N* (and *N* ^+^) being simple. So, let *h* be a lowest reticulation of *D*. Then, the descendants of *h* have to form a subtree. If this subtree had more than one leaf, *N* (and *N* ^+^) would not be simple. Hence, *h* is the parent of a reticulation leaf. If *h* = *r*, the claim follows, since *h* ∈ *D*. So suppose that *h*≠ *r*.

Then, by assumption, in *N, h* lies on a 4-cycle *C*. Since *N* has no near reticulations, *u*_1_ ∉*C* and the root of *N* ^+^ is above *u*_1_. So, in the rooting *N* ^+^, the root was not placed on an edge in *C*. Thus, *C* is also a 4-cycle in *N* ^+^. Again using that *N* has no near reticulations, *h* is the only reticulation of *C*, so *C* ⊆ *D*. Let *t* be the highest node of *C* in *N* ^+^, which exists since *C* has only one reticulation. At least one node *v* ≠ *h, t* on *C* has an outgoing edge {*v, w*} that is not pendent (i.e., *w* is not a leaf), otherwise *N* ^+^ would not be simple or the root of *N* ^+^ would be in *C*. Applying the argument from the previous paragraph to *w* instead of *c*, yields a reticulation *h*′ below *w* (and hence below *c*) that is the parent of a reticulation leaf. If *h*′ = *r*, the claim follows. Otherwise, let *C*′ be the 4-cycle containing *h*′, and let *t*′ be its highest node in *N* ^+^. Then, *t*′ is a descendant of *w*, and hence a proper descendant of *t*. We now repeat the argument with *C*′ in place of *C*. Each repetition gives a 4-cycle whose highest node is a proper descendant of the previous one. As *N* ^+^ is finite and acyclic, this process terminates, and it only stops when *h*′ = *r*. Hence *r* ∈ *D*.

Since *c* is an ancestor of *r* in *N* ^+^, there is a directed path from *c* to *r*. This path has to avoid *u*_1_, since *u*_1_ is a parent of *c*. But then (*u*_1_, *r*) (or the reticulation edge arising from (*u*_1_, *r*) through its subdivision by the root of *N* ^+^) is a shortcut of *N* ^+^. As *N* ^+^ was an arbitrary rooting of *N*, (*u*_1_, *r*) is a proper shortcut of *N*, contradicting *N* ∈ *ℋ*. So, *u*_1_ is adjacent to a leaf, which concludes the proof.

#### Lemma B.12.

*Let N be a simple network in ℋ on X and let x* ∈ *X be a reticulation leaf of N. Then every 4-cycle of N* − *x corresponds to a 4-cycle of N*.

*Proof*. Let *r* be the reticulation above *x*, with parents *u*_1_ and *u*_2_. By Lemma B.1(i), *N* − *x* is obtained by removing *x* and *r* and suppressing both *u*_*i*_. Let *C*′ be a 4-cycle of *N* − *x* and observe that it contains a reticulation *h*. Suppose for contradiction that *C*′ corresponds to a *k*-cycle of *N, k >* 4. Then, one or both *u*_*i*_ must be inserted on *C*′ to obtain *N* from *N* − *x* by Lemma B.1(ii). But then, no matter where the *u*_*i*_ are inserted, *r* and *h* always form a pair of near reticulations, contradicting *N* ∈ *ℋ*.

We can now show that weak quartet-consistency determines the attachment pair of a common reticulation leaf.

#### Lemma B.13.

*Let N*_1_ *and N*_2_ *be weakly quartet-consistent, simple networks in ℋ on X, and let x* ∈ *X be a reticulation leaf of both*.

a. *If N*_1_ − *x* ≅_4_ *N*_2_ − *x, then N*_1_ ≅_4_ *N*_2_.
b. *If N*_1_ − *x* ≅ *N*_2_ − *x, then N*_1_ ≅ *N*_2_.

*Proof*. Let *r*_*i*_ be the parent of *x* in *N*_*i*_ and let {*e*_*i*_, *f*_*i*_} be the attachment pair of *x* in *N*_*i*_ − *x*, which exist by Lemma B.1. Both part (a) and (b) of the lemma follow from the following claim.

*Claim*. If *N*_1_ − *x* ≅_4_ *N*_2_ − *x*, then under the isomorphism of underlying undirected graphs the attachment pairs {*e*_1_, *f*_1_} and {*e*_2_, *f*_2_} coincide.

To see that the claim implies both part (a) and (b) of the lemma, note that *N*_*i*_ is obtained from *N*_*i*_ − *x* by attaching *x* at {*e*_*i*_, *f*_*i*_}. If the attachment pairs coincide, then the isomorphism between *N*_1_ − *x* and *N*_2_ − *x* extends to one between *N*_1_ and *N*_2_. By Lemma B.12, every reoriented 4-cycle of *N*_1_ − *x* and *N*_2_ − *x* corresponds to a 4-cycle of *N*_1_ and of *N*_2_. So, the extended isomorphism between *N*_1_ and *N*_2_ again preserves all edge directions except on its reoriented 4-cycles. This proves part (a). If *N*_1_ − *x* ≅ *N*_2_ − *x*, the isomorphism is the identity, and part (b) follows.

To prove the claim, write 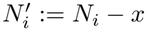, suppose 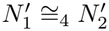, and identify the two networks along the isomorphism. They then have the same underlying undirected graph *G*, and their reticulations differ exactly on a set *S* of reoriented 4-cycles, each of which is also a 4-cycle of *N*_*i*_ by Lemma B.12. We proceed by induction on the number *k* ≥ 1 of reticulations of *N*_1_. If *k* = 1, then 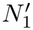 and 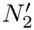 have no reticulations, so only Case 2 applies, which does not use the induction hypothesis.

We first record that no endpoint of an attachment edge in {*e*_*i*_, *f*_*i*_} is a reticulation or a parent of a reticulation in 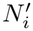, otherwise *N*_*i*_ would contain a pair of near reticulations.

**Case 1:** *some* 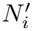 *has a reticulation leaf y not hanging off a* 4*-cycle*. Suppose without loss of generality that 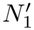 has a reticulation leaf *y* not hanging off a 4-cycle. Then, since 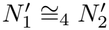, *y* is also a reticulation leaf of 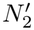 (again not hanging off a 4-cycle). By Lemma B.9, *y* is then a reticulation leaf of *N*_1_ and *N*_2_. Hence, *N*_*i*_ − *y* ∈ *ℋ* by Lemma B.2 because *N*_*i*_ ∈ *ℋ*. By Proposition A.1, *N*_1_ − *y* and *N*_2_ − *y* are weakly quartet-consistent. Then, by Proposition B.6, *N*_1_ − *y* and *N*_2_ − *y* have the same tree-of-blobs. Since deleting *x* and deleting *y* commute,

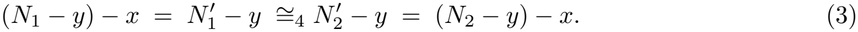

Also observe that *x* is still a reticulation leaf of *N*_1_ − *y* and *N*_2_ − *y*: deleting *y* suppresses only the two parents of the reticulation above *y*, which are not parents of *r*_*i*_ as *N*_*i*_ has no siblings. By the fact recorded above they are not endpoints of *e*_*i*_ or *f*_*i*_ either, so {*e*_*i*_, *f*_*i*_} remains the attachment pair of *x* in (*N*_*i*_ − *y*) − *x*.

We now show that *N*_1_ − *y* ≅_4_ *N*_2_ − *y*, by comparing the two networks blob by blob. Let *B*_*i*_ be the blob of *N*_*i*_ − *y* containing *r*_*i*_, i.e., the blob of *N*_*i*_ − *y* that has {*x*} as part of its leaf partition. Then, *B*_1_ and *B*_2_ correspond to each other due to the common tree-of-blobs. Every other blob 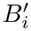 of *N*_*i*_ − *y* does not contain *r*_*i*_ nor does it contain the subdivision nodes of *e*_*i*_ and *f*_*i*_. So, 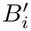 is also a blob of (*N*_*i*_ − *y*) − *x* = (*N*_*i*_ − *x*) − *y*. Since *N*_1_ − *x* ≅_4_ *N*_2_ − *x*, we thus get that 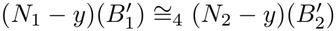 for every pair of corresponding blobs 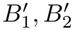. For *B*_*i*_ itself, the networks *M*_*i*_ := (*N*_*i*_ − *y*)(*B*_*i*_) are simple by construction, lie in *ℋ* by Lemma B.2, are weakly quartet-consistent by Proposition A.1, and have fewer than *k* reticulations due to the removal of *y*. Moreover, *x* is still a reticulation leaf in both and *M*_1_ − *x* ≅_4_ *M*_2_ − *x*, by Eq. (3) and since *N*_1_ − *x* ≅_4_ *N*_2_ − *x*. Then, by the induction hypothesis, *M*_1_ ≅_4_ *M*_2_. So, *N*_1_ − *y* ≅_4_ *N*_2_ − *y*.

Then, by the induction hypothesis, the attachment pairs of *x* in *M*_1_ and *M*_2_ coincide under the isomorphism induced by the identification of 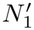 and 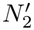, and in particular *M*_1_ ≅_4_ *M*_2_.

But then, as mentioned above, the attachment pair {*e*_*i*_, *f*_*i*_} of *x* in *N*_*i*_ − *x* is the same as in (*N*_*i*_ − *y*) − *x*, so {*e*_1_, *f*_1_} = {*e*_2_, *f*_2_}. This completes the proof of this case.

**Case 2:** *in both* 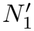 *and* 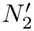 *all reticulation leaves hang off 4-cycles*. Then, in *N*_*i*_, all reticulation leaves other than *x* hang off 4-cycles, since the operations in Lemma B.1 cannot create new reticulation leaves and by Lemma B.12 every 4-cycle of 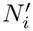 is a 4-cycle of *N*_*i*_. By Lemma B.11, the attachment edges of *x* in *N*_*i*_ − *x* are pendent edges of two leaves *a*_*i*_ ≠ *b*_*i*_. Then, in every displayed tree of *N*_*i*_, *x* forms a *cherry* —a pair of leaves adjacent to the same vertex—with either *a*_*i*_ or *b*_*i*_, and both possibilities occur. Write *Q*_*i*_(*Y*) := Q(*N*_*i*_)|_*Y*_. Then, for any *y* ∉{*x, a*_*i*_, *b*_*i*_}, we have

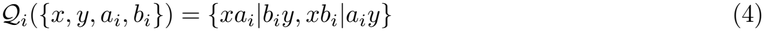

by Proposition A.1. Moreover, by assumption, 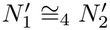, so 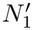 and 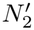 display the same quartets by Lemma B.14.

*Case 2a:* 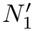 *is not simple*. Then, 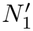 has a cut-edge *e* that is not pendent. So, *e* separates *a*_*i*_ from *b*_*i*_ for both *i*, as otherwise *e* would remain a non-pendent cut-edge of the simple network *N*_*i*_, by Lemma B.1. Now relabel the leaves so that *a*_1_, *a*_2_ lie in a different connected component than *b*_1_, *b*_2_ if *e* is removed. Suppose *a*_1_ ≠ *a*_2_ and let *Y* = {*x, a*_1_, *a*_2_, *b*_1_}. By Eq. (4), *Q*_1_(*Y*) = {*xa*_1_|*a*_2_*b*_1_, *xb*_1_|*a*_1_*a*_2_}. In *N*_2_, the cherry of *x* with *a*_2_ gives *xa*_2_|*a*_1_*b*_1_ ∈ *Q*_2_(*Y*). The cherry with *b*_2_ gives *xb*_1_|*a*_1_*a*_2_ ∈ *Q*_2_(*Y*): this is clear if *b*_2_ = *b*_1_, and otherwise *e* lies in every displayed tree of 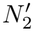, so *x* lies in the same connected component as *b*_1_ if *e* is removed. Hence *Q*_2_(*Y*) = {*xa*_2_|*a*_1_*b*_1_, *xb*_1_|*a*_1_*a*_2_}. So, *Q*_1_(*Y*) ≠ *Q*_2_(*Y*), contradicting that *N*_1_ and *N*_2_ are weakly quartet-consistent. Thus, *a*_1_ = *a*_2_, and likewise *b*_1_ = *b*_2_.

*Case 2b:* 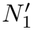 *is simple*. We first show that the pairs {*a*_1_, *b*_1_} and {*a*_2_, *b*_2_} do not share exactly one leaf. Indeed, if *b*_1_ = *b*_2_ =: *b* and *a*_1_ ≠ *a*_2_, then *Y* = {*x, a*_1_, *a*_2_, *b*} is circular in both *Q*(*N*_1_) and *Q*(*N*_2_), with

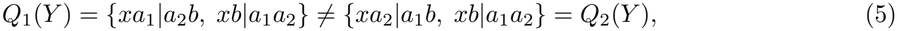

contradicting that *N*_1_ and *N*_2_ are weakly quartet-consistent. It now suffices to show that |{*a*_1_, *b*_1_, *a*_2_, *b*_2_}| ≤ 3. If 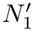 has no reticulation, 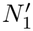 is an unrooted phylogenetic tree on three leaves and this readily follows. Otherwise, since 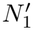 is simple, there is a reticulation leaf *y* ≠ *x*. By Case 2, it hangs off a 4-cycle, and by Lemma B.11, the attachment edges of *y* in 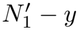 are pendent. Thus, in 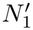, the two parents of the reticulation above *y* each carry a leaf. Since 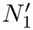 is simple, this implies that it is a 4-sunlet. By the fact recorded above, the endpoints of the attachment edges of *x* are not reticulations nor are they parents of reticulations. But then, since 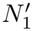 is a 4-sunlet, it has only one possible attachment edge for *x*, a contradiction. So, 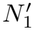 has no reticulation and |{*a*_1_, *b*_1_, *a*_2_, *b*_2_}| ≤ 3.

In all cases, we have {*a*_1_, *b*_1_} = {*a*_2_, *b*_2_}, so the attachment pairs of *x* in *N*_1_ − *x* and *N*_2_ − *x* coincide.

### B.4 From simple networks to arbitrary networks

We now combine the results of the previous subsections. We first show the easy direction of Theorem 3.1 as a separate lemma: reorienting 4-cycles does not change the displayed quartets.

#### Lemma B.14.

*Let N*_1_ *and N*_2_ *be binary semi-directed networks on X without stacked and sibling reticulations. If N*_1_ ≅_4_ *N*_2_, *then N*_1_ *and N*_2_ *are quartet-consistent*.

*Proof*. A displayed tree of a network is obtained by deleting, at each reticulation, one of its two incoming reticulation edges, deleting all leaves not in *X*, and exhaustively suppressing degree two nodes. If a network contains no stacked and sibling reticulations, the deletion of the reticulation edges cannot create leaves not in *X*, so we may discard that operation.

Let *S* be the set of reoriented cycles in *N*_1_ and *N*_2_. Every reticulation not on a cycle in *S* is a reticulation in both *N*_1_ and *N*_2_, so fix a common choice of reticulation edge to delete for all of them. Consider a cycle *C* ∈ *S*. Since *N* contains no stacked or sibling reticulations, *C* contains exactly one reticulation node and three tree nodes. Let *v*_1_, *v*_2_, *v*_3_, *v*_4_ be nodes outside *C* (some of which may be leaves) who are adjacent to a node in *C*, numbered in the cyclic order of *C*, which is the same in *N*_1_ and *N*_2_. Deleting one reticulation edge in *C* turns *C* into a path through its four nodes. After suppressing degree two nodes, *v*_1_, …, *v*_4_ are then arranged like the quartet tree *v*_1_*v*_2_|*v*_3_*v*_4_ for one of the possible deletions, and like the quartet tree *v*_1_*v*_4_|*v*_2_*v*_3_ for the other possible deletion. So, together, the two possible deletions of reticulation edges of *C* have the same effect in *N*_1_ and *N*_2_, independent of where the reticulation is located on *C*. Since each 4-cycle in *S* contains only one reticulation node, the deletions at the different 4-cycles are independent of each other. Thus, the displayed trees—and hence the displayed quartets—of *N*_1_ and *N*_2_ coincide.

We now restate and prove our main result.

#### Theorem 3.1.

*Let N*_1_ *and N*_2_ *be networks in ℋ on X*. *Then N*_1_ ≅_4_ *N*_2_ *if and only if N*_1_ *and N*_2_ *are weakly quartet-consistent*.

*Proof*. The forward implication follows from Lemma B.14, so suppose that *N*_1_ and *N*_2_ are weakly quartet-consistent. It suffices to prove the result for the case where both *N*_1_ and *N*_2_ are simple. Otherwise, by Proposition B.6 they have the same tree-of-blobs *T*. As *N*_1_ and *N*_2_ have no 2-blobs by Corollary B.5, the blobs of each *N*_*i*_ correspond to the internal nodes of *T*. Moreover, for every blob *B* the networks *N*_*i*_(*B*) are simple, lie in *ℋ* by Lemma B.2(b), are networks on the same leaf set and are weakly quartet-consistent by Proposition A.1. So, proving the result for simple networks lifts to the general case by pairwise comparing the networks induced by the blobs.

We proceed by induction on the number of leaves *n* = |*X*|. First consider the base case with *n* ≤ 4. If *n* ≤ 3, then both *N*_1_ and *N*_2_ are the unique unrooted, binary, phylogenetic tree on *X* by Lemma B.4(a), so *N*_1_ ≅ *N*_2_. If *n* = 4, then *N*_1_ and *N*_2_ are both 4-sunlets by Lemma B.4(b). It then readily follows from the fact that *N*_1_ and *N*_2_ are weakly quartet-consistent that *N*_1_ ≅_4_ *N*_2_; see, e.g., (Baños 2019).

Let *n* ≥ 5. A binary tree on at least four leaves has an internal edge and is not simple, so both networks have a reticulation. By Lemma B.10 there is a leaf *x* ∈ *X* that is a reticulation leaf of both *N*_1_ and *N*_2_. Then *N*_*i*_ − *x* lies in *ℋ* by Lemma B.2(a) and *N*_1_ − *x, N*_2_ − *x* are weakly quartet-consistent by Proposition A.1. The networks *N*_*i*_ − *x* need not be simple, so we compare them blob by blob. By Proposition B.6 they have the same tree-of-blobs, and as they have no 2-blobs by Corollary B.5, their blobs correspond to the internal nodes of *T*. For every blob *B*, the networks (*N*_*i*_ − *x*)(*B*) are simple, lie in *ℋ* by Lemma B.2(b), are networks on the same leaf set, have at most *n* − 1 leaves, and are weakly quartet-consistent by Proposition A.1. So, (*N*_1_ − *x*)(*B*) ≅_4_ (*N*_2_ − *x*)(*B*) by the induction hypothesis, implying that *N*_1_ − *x* ≅_4_ *N*_2_ − *x*. By Lemma B.13(a), we obtain *N*_1_ ≅_4_ *N*_2_.

Finally, we restate and prove Corollary 3.2 from the main text, which shows that the orientation of 4-cycles is determined as soon as the 4-sunlet subnetworks can be told apart.

#### Corollary 3.2.

*Proof*. The forward implication is clear. For the backward implication, we can follow analogous arguments as in the proof of Theorem 3.1. In particular, we may again assume by Propositions A.1 and B.6, and by Lemma B.2(b), that *N*_1_ and *N*_2_ are simple. We again proceed by induction on the number of leaves *n* = |*X* |.

The base case of the induction, where *n* ≤ 4, again follows from Lemma B.4. However, by our additional assumption on the 4-sunlet subnetworks, we can now conclude *N*_1_ ≅ *N*_2_ for the case where *n* = 4 (i.e., when both *N*_*i*_ are 4-sunlets). The remainder of the proof remains the same, except for relying on Lemma B.13(b) instead of (a) to obtain *N*_1_ ≅ *N*_2_ instead of *N*_1_ ≅_4_ *N*_2_ in the final step.

## C Proofs of the identifiability results

In this appendix, we prove Theorems 3.3 and 3.4. Both proofs follow the same approach. We show that two networks in *ℋ* with the same values for the summary statistics are weakly quartet-consistent, so that they are isomorphic up to the orientation of 4-cycles by Theorem 3.1. For identifiability of the full topology, we additionally show that their 4-sunlet subnetworks are isomorphic and apply Corollary 3.2. We first restate and prove Theorem 3.3 from the main text, on models of gene tree formation. We use the following fact throughout. Under all three models of gene tree formation, the qCFs of a subnetwork *N* |_*Y*_ are the qCFs of *N* on the four-element subsets of *Y* (Allman et al. 2025a).

### Theorem 3.3.

a. *Under* DT, *semi-directed networks in ℋ are fully identifiable up to* ≅_4_ *from qCFs with one sample per taxon*.
b. *Under* NMSC_*com*_, *and under* NMSC_*ind*_ *with no anomalies, semi-directed networks in ℋ are generically identifiable up to* ≅_4_ *from qCFs with one sample per taxon*.
c. *Under* NMSC_*com*_, *and under* NMSC_*ind*_ *with no anomalies, semi-directed networks in ℋ are generically identifiable from qCFs with two samples per taxon*.

*Proof*. Let *N*_1_, *N*_2_ ∈ *ℋ* with 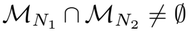, where in (b) and (c) a set of measure zero is first removed from each parameter set. Let *Y* ⊆ *X* be a four-element set.

For (a), every gene tree under DT is displayed by *N*_*i*_, and every displayed tree occurs with positive probability. So the qCF of a quartet tree on *Y* is positive if and only if *N*_*i*_ displays it. By Proposition A.1, the qCFs therefore determine *Q*(*N*_*i*_). Hence *Q*(*N*_1_) = *Q*(*N*_2_), so *N*_1_ and *N*_2_ are quartet-consistent, and in particular they are weakly quartet-consistent. Thus, *N*_1_ ≅_4_ *N*_2_ by Theorem 3.1.

For (b), we show that *N*_1_ and *N*_2_ are again weakly quartet-consistent. First, the tree-of-blobs of *N*_*i*_|_*Y*_ is generically identifiable from the qCFs of *Y* (Allman et al. 2025a, Proposition 5.1), see also (Allman et al. 2023) and (Rhodes et al. 2025, Corollary 6.6). So *N*_1_|_*Y*_ has the cut-edge split *ab*|*cd* if and only if *N*_2_|_*Y*_ has. By (Rhodes et al. 2025, Lemma 5.1) and Proposition A.1, this holds if and only if *Q*(*N*_*i*_)|_*Y*_ = {*ab*|*cd*}. Hence *Y* is resolved in both networks with the same quartet tree, or in neither. Second, suppose that *Y* is circular in both networks, and that *N*_1_ displays the quartet trees *ab*|*cd* and *ac*|*bd* on *Y*. Then the qCFs of *Y* have the form (*p, q, r*) with *p, q > r* (Rhodes et al. 2025, Proposition 6.5). That proposition is stated for four-taxon networks arising from outer-labeled planar blobs, but its proof only uses the two displayed quartet trees, together with the absence of anomalies under NMSC_ind_. So the two largest qCFs of *Y* are those of the quartet trees displayed by *N*_1_. As *N*_2_ also displays exactly two quartet trees on *Y*, the same argument shows that these are the two quartet trees with the largest qCFs, namely *ab*|*cd* and *ac*|*bd*. So *Q*(*N*_1_)|_*Y*_ = *Q*(*N*_2_)|_*Y*_. Hence *N*_1_ and *N*_2_ are weakly quartet-consistent, and *N*_1_ ≅_4_ *N*_2_ by Theorem 3.1.

For (c), the qCFs with two samples per taxon include those with one sample per taxon, so *N*_1_ and *N*_2_ are weakly quartet-consistent as shown above. By Corollary 3.2, it remains to show that *N*_1_|_*Y*_ ≅ *N*_2_|_*Y*_ whenever both are 4-sunlets. These two 4-sunlets display the same two quartet trees, so they have the same circular order. For *y* ∈ *Y*, the network *N*_*i*_|_*Y \{y}*_ = (*N*_*i*_|_*Y*_)|_*Y \{y}*_ is a tree if *y* is the reticulation leaf of *N*_*i*_|_*Y*_, and has a 3-cycle otherwise. With two samples per taxon, whether a network on three taxa has a non-trivial 3-blob is generically identifiable from the qCFs (Allman et al. 2025a, Proposition 5.4). So *N*_1_|_*Y*_ and *N*_2_|_*Y*_ have the same reticulation leaf, and *N*_1_|_*Y*_ ≅ *N*_2_|_*Y*_. Hence *N*_1_ ≅ *N*_2_ by Corollary 3.2.

We now restate and prove Theorem 3.4 from the main text, on models of sequence evolution.

### Theorem 3.4.

*Under* DT *with JC or K2P, semi-directed networks in ℋ are fully identifiable from site pattern frequencies with one sample per taxon*.

*Proof*. The transition matrices of the model lie in the parameter space of (Brits et al. 2026), on which the results below hold for all parameter values. Moreover, both (Englander et al. 2025) and (Brits et al. 2026) consider networks with parallel edges suppressed, and (Englander et al. 2025) also assumes that 2-blobs are suppressed, both of which networks in *ℋ* never have by Observation 2.2 and Corollary B.5. Let *N*_1_, *N*_2_ ∈ *ℋ* with 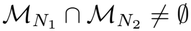. If *Q*(*N*_1_)|_*Y*_ ≠ *Q*(*N*_2_)|_*Y*_ for some four-element *Y* ⊆ *X*, then 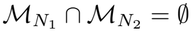 by (Englander et al. 2025, Theorem 2.11). So *N*_1_ and *N*_2_ are quartet-consistent, and in particular weakly quartet-consistent. Now let *Y* be a four-element set for which *N*_1_|_*Y*_ and *N*_2_|_*Y*_ are 4-sunlets. If *N*_1_|_*Y*_ ≇ *N*_2_|_*Y*_, the models of *N*_1_|_*Y*_ and *N*_2_|_*Y*_ are disjoint (Brits et al. 2026, Lemma 4.7), and hence so are 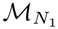 and 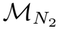 (Brits et al. 2026, Theorem 3.6). So *N*_1_|_*Y*_ ≅ *N*_2_|_*Y*_, and *N*_1_ ≅ *N*_2_ by Corollary 3.2.

## Supplementary Material for

This supplement contains additional material for the main text. In Section S1, we compare the class ℋ with other network classes from the literature—those that are weakly normal, and a previously described subclass of strongly tree-child, galled networks. In Section S2, we consider networks with small cycles and blobs. We use the notation and definitions of the main text. Sections, figures and results without the prefix S refer to the main text and its appendices.

### S1 Comparison with other classes of networks

#### S1.1 Weakly normal networks

A rooted network is *tree-child* if every non-leaf node has a child that is a tree node or a leaf, and *normal* if it is tree-child and has no shortcuts. We call a semi-directed network *strongly tree-child* if all of its rootings are tree-child (see also (Holtgrefe et al. 2026; Maxfield et al. 2025)), and *weakly normal* if at least one of its rootings is normal. We first show that, for binary networks, having no stacked or sibling reticulations is the same as being strongly tree-child.

An *omnian* of a semi-directed network is a node with at most one incident undirected edge and at least one outgoing directed edge. In (Holtgrefe et al. 2026, Theorem 5) it was shown that a binary, semi-directed network without parallel edges is strongly tree-child if and only if it has no omnian. This gives the following characterization.

##### Lemma S1.1.

*A binary semi-directed network is strongly tree-child if and only if it has no stacked and no sibling reticulations*.

*Proof*. Let *N* be a binary semi-directed network. Since *N* is binary and outgoing directed edges are reticulation edges, an omnian is either a reticulation whose child is a reticulation, or a tree node with two outgoing reticulation edges. So *N* has an omnian if and only if it has stacked or sibling reticulations. If *N* has no parallel edges, the lemma follows from (Holtgrefe et al. 2026, Theorem 5). Otherwise, *N* has parallel edges (*u, r*), so *r* is a sibling of itself, and we show that *N* is not strongly tree-child. Take a rooting of *N*. If its root subdivides one of the parallel edges, move it to the third edge incident to *u*. In the resulting rooting, *r* is the only child of *u*, so it is not tree-child.

Recall that a semi-directed network is *weakly normal*, if it has a rooting that is normal, that is, a rooting that is tree-child and has no shortcuts.

##### Lemma S1.2.

*A binary, weakly normal, semi-directed network is strongly tree-child*.

*Proof*. Let *N* be a binary, weakly normal, semi-directed network and let *N* ^+^ be a normal rooting of *N*. Its root does not subdivide a reticulation edge (*u, h*), since the edge from the root to *h* would then be a shortcut. So every reticulation edge of *N* remains a reticulation edge in *N* ^+^, and every reticulation of *N* is a reticulation of *N* ^+^ with the same parents. So if *N* has stacked or sibling reticulations, then so does *N* ^+^. But a stacked pair gives a reticulation whose only child is a reticulation. A sibling pair gives a node whose two children are reticulations, or which has two parallel edges to one reticulation. In both cases *N* ^+^ is not tree-child, contradicting that it is normal. So, *N* has no stacked and no sibling reticulations, and it is strongly tree-child by Lemma S1.1.

##### Proposition S1.3.

*A binary, weakly normal, semi-directed network without near stacked and near sibling reticulations lies in ℋ*.

*Proof*. Let *N* be a binary, weakly normal, semi-directed network without near stacked and near sibling reticulations. We now show that *N* has all properties of Definition 2.3.

Property (ii) holds by assumption, and property (i) holds by Lemma S1.2. For (iii), let *N* ^+^ be a normal rooting of *N* and let *B* be a blob of *N*. Then, there exists a rooting *N* (*B*)^+^ of *N* (*B*) that directs the edges of *B* as *N* ^+^ does. Since *N* ^+^ is normal, *N* (*B*)^+^ is normal, and in particular it has no shortcuts. Thus, no reticulation edge of *B* is a proper shortcut, showing that property (iii) is satisfied.

The inclusion in Proposition S1.3 is strict, for two reasons, illustrated in Figure S1(a) and (b). First, our class is defined per blob: in the network *N*_1_ of Figure S1(a), the networks induced by each blob have a normal rooting, but no rooting of *N*_1_ is normal. Second, even for a simple network, the rooting that avoids a given shortcut may depend on the edge: the simple network *N*_2_ of Figure S1(b) has no normal rooting, yet each of its reticulation edges is not a shortcut in some rooting. Both networks lie in *ℋ*, so *ℋ* contains networks that are not weakly normal.

**Figure S1:**
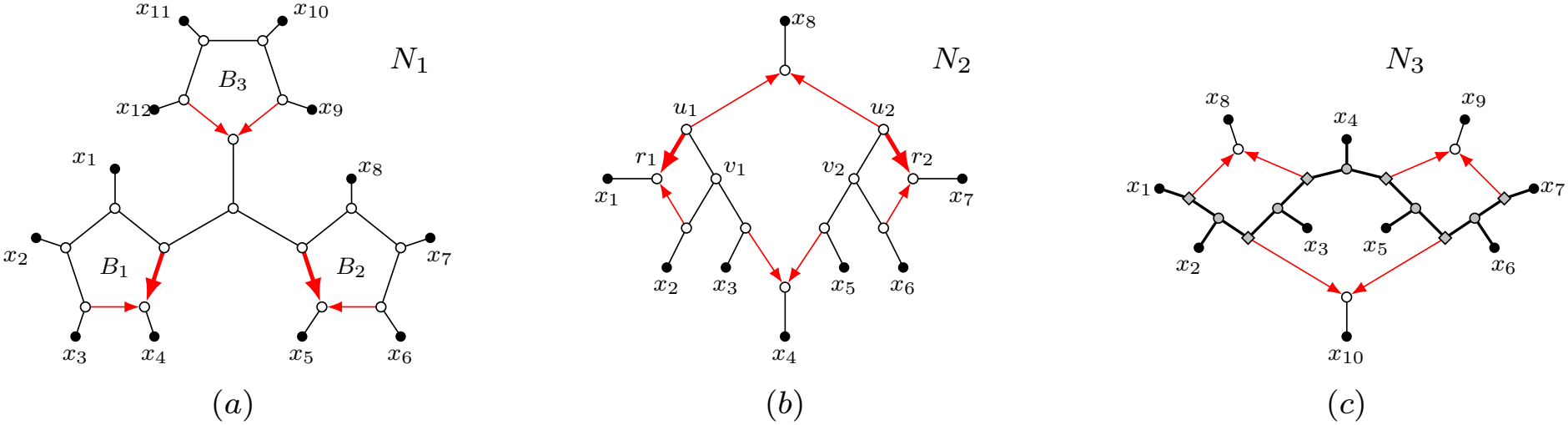
(a) A binary, semi-directed network *N*_1_ on *{x*_1_, …, *x*_12_*}*. The network is not weakly normal since the two bold reticulation edges are shortcuts in every rooting of the network. The network does lie in *H*, since there exist rootings of the networks *N*_1_(*B*_1_) and *N*_1_(*B*_2_) induced by the blobs *B*_1_ and *B*_2_, in which the two bold reticulation edges are not shortcuts. (b) A simple, binary, semi-directed network *N*_2_ on *{x*_1_, …, *x*_8_*}*. The network is not weakly normal, since in every rooting of the network one of the two bold reticulation edges is a shortcut. The network does lie in *H*, since these two reticulation edges are not proper shortcuts: in the rooting of the network at *{u*_*i*_, *v*_*i*_*}*, the edge (*u*_*i*_, *r*_*i*_) is not a shortcut, *i ∈ {*1, 2*}*. (c) A binary, semi-directed network *N*_3_ on *{x*_1_, …, *x*_10_*}* that lies in 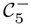. Deleting its three reticulations and the reticulation leaves *x*_8_, *x*_9_ and *x*_10_ yields the unreduced skeleton tree, consisting of the bold edges, the gray nodes and the leaves in *{x*_1_, …, *x*_7_*}*. The skeleton tree is then obtained by suppressing the gray nodes drawn as diamonds.

#### S1.2 Galled networks and the class 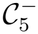

Allman et al. (2025a) study classes *C*_*k*_, *k* ≥ 3, of binary, galled, strongly tree-child, semi-directed networks in which every reticulation lies on a sufficiently large cycle. They show that semi-directed networks in *C*_5_ are identifiable from qCFs under the DT, NMSC_com_ and NMSC_ind_ models with one sample per taxon (see Section 2 for definitions), and for networks in *C*_4_ under the NMSC_com_ and NMSC_ind_ models with two samples per taxon (Allman et al. 2025a, Theorem 5.7). These results use edge lengths to locate where the reticulation edges attach. Under NMSC_com_ and NMSC_ind_, these lengths are obtained from the qCFs, and under DT, where qCFs do not depend on edge lengths, from metric gene trees. Using only topological quartet information, they obtain identifiability under the same three models with one sample per taxon for a subclass of *C*_5_ (Allman et al. 2025a, Remark 5 and Proposition 5.8), which we denote by 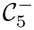 and define in Definition S1.5. As Theorem 3.1 is also based on topological quartet information alone, 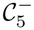 is a natural class to compare with *ℋ*.

We show that 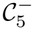 is contained in *ℋ* (Proposition S1.6). The inclusion is strict, as networks in *ℋ* need not be galled: for example, the network in Figure 2(b) lies in *ℋ* but not in 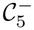. Since networks in 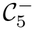 have no 4-cycles, the inclusion remains strict when *ℋ* is restricted to networks without 4-cycles. In contrast, *C*_5_ and *C*_4_, whose identifiability also required edge-length information, are incomparable with *ℋ*. They may contain near sibling reticulations, while *ℋ* contains networks that are not galled.

To show that galled networks without parallel edges satisfy condition (iii) of Definition 2.3, we need one more notion. Deleting all reticulation edges of a semi-directed network *N* leaves a graph of undirected edges. Exactly one of its components contains no reticulation: the *root component* of *N*. A rooting of *N* can place its root on any edge of the root component (Maxfield et al. 2025).

##### Lemma S1.4.

*A binary, galled, semi-directed network without parallel edges has no proper shortcuts*.

*Proof*. Let *N* be a binary, galled, semi-directed network without parallel edges. Let *B* be a blob of *N*, let (*u, r*) be a reticulation edge of *B*, and let *w* be the other parent of *r*. Then *u* ≠ *w*, as *N* has no parallel edges. As *N* is galled, the two reticulation edges (*u, r*) and (*w, r*) lie on a cycle *C* containing no other reticulation edge. So, *P* = *C* − *r* is a path between *u* and *w* without reticulation edges. Moreover, the nodes of *P* are tree nodes, as otherwise *P* would have to contain a reticulation edge.

In a galled network, every reticulation is a lowest node of its blob (Allman et al. 2025a, Section 3). Thus, in *N* (*B*), the child of every reticulation is a leaf, so no edge of *P* lies below a reticulation. Hence, *P* is fully contained in the root component of *N* (*B*), and thus *N* (*B*) has a rooting *N* (*B*)^+^ whose root subdivides an edge of *P* (Maxfield et al. 2025). So, in *N* (*B*)^+^, all edges of *P* are directed away from the root. Since every node of *P* is a tree node, it has a unique parent. Moving along *P* away from the root, each node is entered from its predecessor on *P*. So the ancestors of a node of *P* are exactly the nodes of *P* between it and the root. In particular, the ancestors of *w* are the nodes of *P* between the root and *w*. These do not include *u*, so (*u, r*) is not a shortcut in this rooting. Hence (*u, r*) is not a proper shortcut.

To define 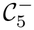, we need the skeleton tree of a blob. For a blob *B* of a galled, semi-directed network *N*, the *unreduced (root) skeleton tree* 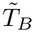 is obtained from *N* (*B*) by deleting all reticulations and reticulation leaves, together with their incident edges. The *(reduced root) skeleton tree T*_*B*_ is obtained from 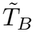 by suppressing all nodes of degree two. So, each edge *e* of *T*_*B*_ corresponds to a path in 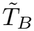, and a reticulation edge of *B attaches* to *e* if its tail lies on this path. See Figure S1(c) for an example.

##### Definition S1.5.

A semi-directed network *N* on *X* lies in the class 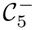 if:

i. *N* is binary;
ii. *N* is strongly tree-child;
iii. *N* is galled;
iv. for every blob *B* of *N* and all reticulation edges (*u, r*) and (*u*′, *r*) of *B*, the edges (*u, r*) and (*u*′, *r*) attach to distinct, non-adjacent edges of the skeleton tree *T*_*B*_; and
v. for every blob *B* of *N* and all reticulation edges (*u, r*) and (*u*′, *r*′) of *B* with *r* ≠ *r*′, the edges (*u, r*) and (*u*′, *r*′) attach to distinct edges of the skeleton tree *T*_*B*_.

*Remark* S1.1. Conditions (i)–(iv) describe the networks in *C*_5_, and (v) is the additional condition of (Allman et al. 2025a, Proposition 5.8). Replacing “distinct, non-adjacent edges” by “distinct edges” in (iv), and again dropping (v), gives the networks in *C*_4_. So 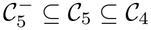.

*Remark* S1.2. Our formulation of these classes differs slightly from that of Allman et al., but is equivalent. First, their classes do not require networks to be binary, but their identifiability results are for binary networks only. We include (i) for convenience. Second, they impose (ii) and (iii) on *N* (*B*) for every blob *B*, instead of on *N*. Every cycle of *N* lies in a single blob, so *N* is galled if and only if every *N* (*B*) is. Similarly, stacked and sibling reticulations lie in the same blob *B*, and they are stacked or siblings in *N* if and only if they are in *N* (*B*). So by Lemma S1.1, *N* is strongly tree-child if and only if every *N* (*B*) is. Third, they phrase (iv) in terms of cycle sizes. They require that for every reticulation leaf *y* incident to a reticulation *r* of *N* (*B*), restricting *N* (*B*) to *y* and the leaves that are not reticulation leaves gives a network whose only non-trivial blob is a cycle with at least five nodes (at least four for *C*_4_). This cycle has three nodes if the two reticulation edges incident to *r* attach to the same edge of *T*_*B*_, four if they attach to distinct edges sharing an endpoint, and at least five otherwise. So their condition is equivalent to (iv).

##### Proposition S1.6.

*Let N be a semi-directed network in* 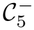. *Then, N lies in ℋ and has no* 4*-cycles. Proof*. Let 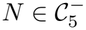. We show that *N* has all properties of Definition 2.3 that define the class *ℋ* and that

*N* has no 4-cycles. *N* is binary by Definition S1.5(i). By Definition S1.5(ii) and Lemma S1.1, *N* has no stacked and no sibling reticulations, so property (i) holds.

For (ii), suppose first that *r*_1_ and *r*_2_ are near stacked reticulations of a blob *B*, and let *v* be the child of *r*_1_ and a parent of *r*_2_. Then *r*_1_ is an ancestor of *r*_2_ in *B*. This contradicts that *r*_1_ is a lowest node of *B*, as *N* is galled (Allman et al. 2025a, Section 3).

Next, let (*u, r*) be a reticulation edge of a blob *B*. Then *u* is not a reticulation, as *u* and *r* would be stacked. It is not adjacent to a reticulation other than *r*, as these would be siblings or near stacked. So *u* has degree two in 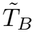. Hence *u* is not a node of *T*_*B*_, and (*u, r*) attaches to an edge of *T*_*B*_.

Now suppose that *r*_1_ and *r*_2_ are near sibling reticulations of a blob *B*, with adjacent parents *v*_1_ of *r*_1_ and *v*_2_ of *r*_2_, where *v*_1_ ≠ *v*_2_ and *r*_1_ = *r*_2_ is allowed. By the above, *v*_1_ and *v*_2_ have degree two in 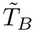. The edge between them is not deleted, as neither is a reticulation. So *v*_1_ and *v*_2_ lie on the same path of 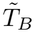 that corresponds to an edge of *T*_*B*_. Hence (*v*_1_, *r*_1_) and (*v*_2_, *r*_2_) attach to the same edge of *T*_*B*_. This contradicts (iv) if *r*_1_ = *r*_2_, and (v) otherwise. So, *N* satisfies property (ii) of Definition 2.3.

Property (iii) of Definition 2.3 holds by Lemma S1.4, as *N* is galled and has no parallel edges, as these would make their reticulation a sibling of itself.

We now show that *N* has no 4-cycles. Let *C* be such a cycle, lying in a blob *B*. Every cycle of a semi-directed network contains a reticulation whose two reticulation edges both lie on the cycle (Holtgrefe et al. 2026). So *C* consists of a reticulation *r*, its parents *u*_1_ and *u*_2_, and a node *q* adjacent to *u*_1_ and *u*_2_. By the above, *q* is not a reticulation, and *u*_1_ and *u*_2_ have degree two in 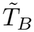. If *q* also has degree two in 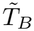, then (*u*_1_, *r*) and (*u*_2_, *r*) attach to the same edge of *T*_*B*_. Otherwise they attach to distinct edges of *T*_*B*_ that share the endpoint *q*. Both cases contradict property (iv) of Definition S1.5.

### S2 Networks with small cycles and blobs

Networks in *ℋ* have no parallel edges (i.e., no 2-cycles), no 3-cycles and no 2-blobs (Observation 2.2 and Corollary B.5). Such small structures are invisible in quartets: suppressing a 2-cycle, 2-blob, 3-cycle or 3-blob does not change the displayed trees of a network. So from displayed quartets, the best one can hope for is to recover a network after suppressing these structures. In this section, we show that this is possible for networks whose suppressed version lies in *ℋ*, and we discuss the consequences for identifiability.

Let *N* be a semi-directed network on *X*, and let *G* be a 2-cycle, 2-blob, 3-cycle, or 3-blob of *N*. By *suppressing G*, we mean replacing *G* by a single node *v* and, if *v* has degree two, subsequently suppressing *v*. Note that *v* will have degree two if *G* was a 2-cycle or 2-blob, and it will have degree three if *G* was a 3-cycle or 3-blob. The *reduction R*(*N*) of *N* is the semi-directed network obtained by exhaustively suppressing 2-cycles, 2-blobs, 3-cycles, and 3-blobs. Observe that *R*(*N*) is still a valid semi-directed network. See Figure S2 for an example.

**Figure S2:**
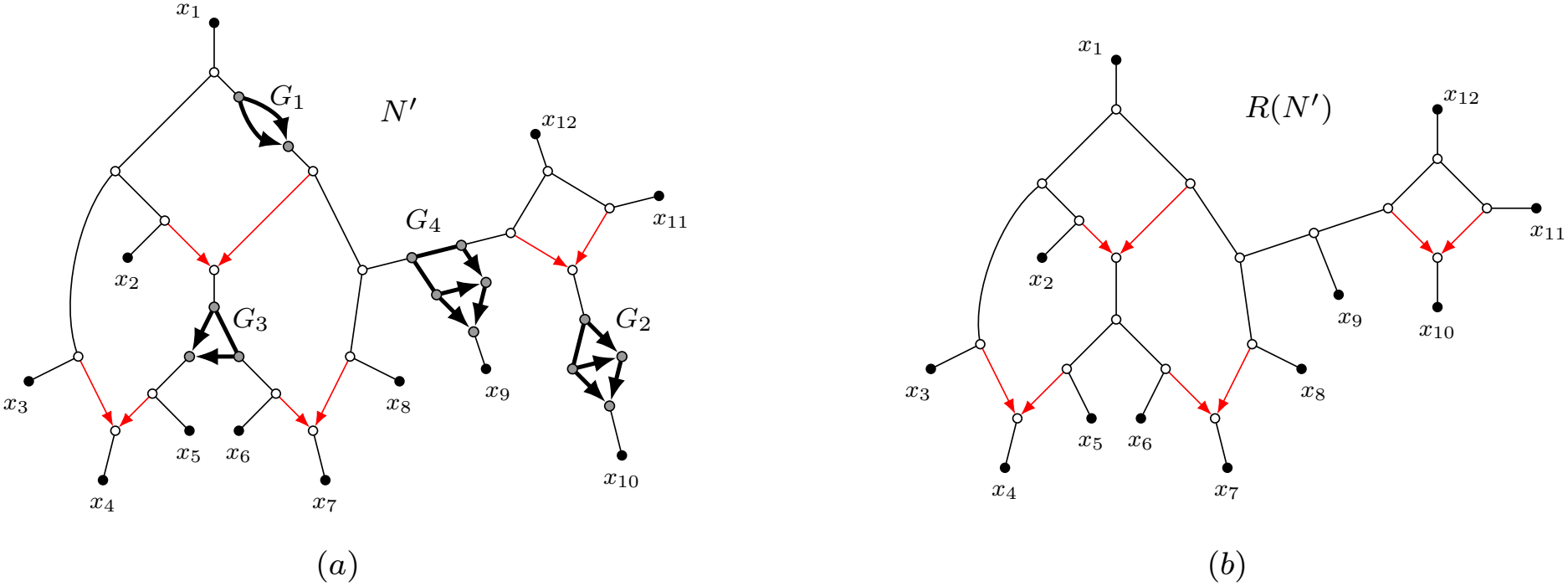
(a) A binary, semi-directed network *N*′ on *X* = *{x*_1_, …, *x*_12_*}* in the class *ℋ* ^*∗*^, with a 2-cycle *G*_1_, a 3-cycle *G*_2_, a 2-blob *G*_3_, and a 3-blob *G*_4_. (b) The reduction *R*(*N*′) of *N*′, obtained by suppressing *G*_1_, …, *G*_4_. This is the network *N* from Figure 2(b), which lies in the class *ℋ*.

It is easily seen that the suppression of 2-cycles, 2-blobs, 3-cycles, and 3-blobs does not change the displayed trees of a network, and hence we observe the following.

**Observation S2.1**. *Let N be a binary, semi-directed network on X*. *Then, Q*(*N*) = *Q*(*R*(*N*)).

We now define the extended class *ℋ* ^*∗*^. Note that *ℋ* ⊂ *ℋ* ^*∗*^.

#### Definition S2.2.

A semi-directed network *N* lies in the class *ℋ*^*∗*^ if *R*(*N*) lies in *ℋ*.

#### Theorem S2.3.

*Let N*_1_ *and N*_2_ *be networks in ℋ* ^*∗*^ *on X*. *Then, R*(*N*_1_) ≅_4_ *R*(*N*_2_) *if and only if N*_1_ *and N*_2_ *are weakly quartet-consistent*.

*Proof*. By Observation S2.1, *Q*(*N*_*i*_) = *Q*(*R*(*N*_*i*_)). Moreover, by Definition S2.2, *R*(*N*_*i*_) ∈ *ℋ*. The theorem then follows by applying Theorem 3.1 to *R*(*N*_1_) and *R*(*N*_2_).

Theorem S2.3 extends the results of Section 3 that identify networks up to ≅_4_, with *R*(*N*) in place of *N* : any summary that makes two networks in *ℋ*^*∗*^ weakly quartet-consistent identifies *R*(*N*) up to ≅_4_. In the proofs of Theorem 3.3(a) and (b), weak quartet-consistency follows from results that hold for arbitrary binary networks (Allman et al. 2025a; Rhodes et al. 2025), so *R*(*N*) is identifiable up to ≅_4_ from qCFs under the same models. The same holds for site pattern frequencies under JC and K2P, as the results in (Englander et al. 2025) extend to networks with parallel edges and 2-blobs once these are suppressed.

## Footnotes

1 At the time of writing, this version is available in a development branch of `SNaQ` (`treechild-galled`), to which we refer here as v2.0.

